# Host-associated bacteria modulate microalgal resilience across the pollutant chemical space

**DOI:** 10.64898/2026.12.09.771918

**Authors:** Soraya M. Zwahlen, Vanessa Pahl, Richard Jacoby, Kevin Moog, Laurine Planat, Thomas Beavis, Sara Benito Vaquerizo, Maria Zimmermann-Kogadeeva, Michael Zimmermann, Flora Vincent

## Abstract

Chemical pollutants reach every corner of the ocean, but their effects on foundational phytoplankton and their ecological interactions remain largely unknown. We screened 670 contaminants, spanning pesticides, pharmaceuticals, industrial chemicals, personal care products and food additives, against the cosmopolitan diatom *Chaetoceros neogracilis,* with or without its close-to-nature microbiome. 16% of compounds reduced diatom growth, despite only 1% being classified as algicidal, revealing widespread off-target toxicity. Beyond providing modest but broad protection against chemical pollution, the microbiome reversed effects of 19 compounds from lethal to non-lethal or vice versa. Using bacterial synthetic communities to investigate the underlying mechanisms, we show that *Halopseudomonas litoralis* and *Limnobacter thiooxidans* protect the diatom by degrading 4-aminophenol, a prevalent metabolite of acetaminophen (paracetamol). These findings suggest that associated bacteria may act as bioremediation partners, safeguarding algal fitness in a polluted ocean.

## Main

Chemical pollution is one of the most pervasive and poorly understood pressures on marine ecosystems worldwide (*1*). For example, an estimated 710 tons of pesticides enter the ocean through agricultural runoff and wastewater each year (*2*), and pharmaceuticals, personal care products, industrial chemicals, and other emergent pollutants are detected in the most remote parts of the oceans such as the Antarctic sea and the Mariana trench (*3*, *4*). Even areas designated for marine protection are not insulated from this pressure, with sewage contamination detected in 73% of marine protected areas (*5*). Worryingly, many anthropogenic compounds persist in the environment and have off-target effects on wild organisms (*6*), but our understanding of their ecological impacts remains highly incomplete. Ecotoxicology has historically focused on multi-cellular organisms like fish and invertebrates (*7*), leaving marine microorganisms comparatively understudied, despite them accounting for 62% of the ocean’s biomass and underpinning ecosystem function (*8*). Among these microorganisms, phytoplankton are particularly important: they account for roughly half of global carbon fixation each year and form the foundation of marine food webs (*9*).

Phytoplankton productivity depends on close interactions with other microorganisms (*10*), such as with symbiotic bacteria supplying nutrients essential for phytoplankton growth (*11*). Disruption of these delicate interactions can reverberate beyond the microbial community itself, altering carbon sequestration, biogeochemical cycles and the productivity of marine food webs (*12*). Yet, how chemical pollution disrupts these interactions remains poorly understood. Most ecotoxicological studies rely on single-species assays that overlook ecological interactions (*13*). Although herbicides (*14*), heavy metals (*15*), hydrocarbons (*16*), and certain insecticides and fungicides (*17*) are known to impair phytoplankton growth, little is known about whether, and how, microbial interactions influence their pollutant tolerance, recovery, and resilience. This underscores the need for model systems that can mechanistically capture the phytoplankton holobiont.

Here, we show that microalgae-associated bacteria shape their host’s resilience against pollutant stress. We establish a xenic-axenic model system using the cosmopolitan diatom *Chaetoceros neogracilis,* and screen the effects of 670 diverse chemical pollutants on algal growth in the presence or absence of its native microbiome. We then investigate the underlying mechanisms focusing on one of these compounds, the environmentally abundant acetaminophen (paracetamol) degradation product 4-aminophenol, combining bacterial isolation and reconstitution of synthetic communities, liquid chromatography-coupled mass spectrometry (LC-MS/MS), and genomic sequencing. Our results demonstrate how bacterial metabolic activity can directly determine phytoplankton survival under chemical stress, and suggest bioremediation as a previously underappreciated function of diatom-bacteria symbiosis in a polluted ocean.

## Results and discussion

### A screening platform for testing the functional role of bacteria in diatom survival under pollutant stress

To test the functional role of host-associated bacteria for phytoplankton under pollutant stress, we focused on the ecologically relevant microalgae *Chaetoceros,* one of the most dominant, wide-spread, and diverse genera of diatoms (*18*, *19*). We isolated single cells of *Chaetoceros neogracilis* from surface water off the coast of Tallinn, Estonia in the Baltic Sea (Fig. 1A). The Baltic sea is Europe’s most polluted sea due to its high population density and limited water exchange, with 94% of its ecosystem area disturbed by contaminants (*20*, *21*), making it a prime environment for toxicity studies. We characterised the diatom-associated bacterial communities through sequence-based analysis of bacteria co-isolated *in situ* with three individual *C. neogracilis* cells, which revealed the presence of 28 distinct bacterial genera (Fig. 1B). A monoclonal culture of *C. neogracilis* was established in nutrient-supplemented medium and successfully axenised using an antibiotic cocktail of streptomycin, gentamycin, ciprofloxacin, chloramphenicol, and ampicillin. Axenicity was confirmed by confocal microscopy (Fig. 1C). The diatom appeared morphologically healthy (Fig. 1C), grew rapidly (Fig. 1D, fig. S1A, B) and exhibited high photosynthetic performance (Fv/Fm, Fig. 1E) both in the presence of its associated bacteria (before the axenisation process) and in their absence (after the axenisation process). After continuous culturing for six months, the microbiome of the xenic diatoms stabilised at 14 distinct genera (Fig. 1F), and further decreased to 11 core genera in the following two years (fig. S1C, D), in line with previous observations of laboratory-kept diatom microbiomes (*22*). Both host-attached and free-living (non-attached) bacterial communities were dominated by *Flavobacterium, Limnobacter,* and *Halopseudomonas*. Additionally, the host-attached community was enriched with *Rheinheimera, Sphingorhabdus,* and *Pseudorhodobacter*, and the free-living community was enriched with *Yoonia-Loktanella,* and *Acidovorax* (Fig. 1F). Bacteria grew exponentially for the first five days in co-culture with their diatom host, and remained in stationary phase for the rest of the cultivation (Fig. 1G). Altogether, we established a xenic-axenic diatom model system with a simplified, close-to-nature microbiome.

**Figure 1.**
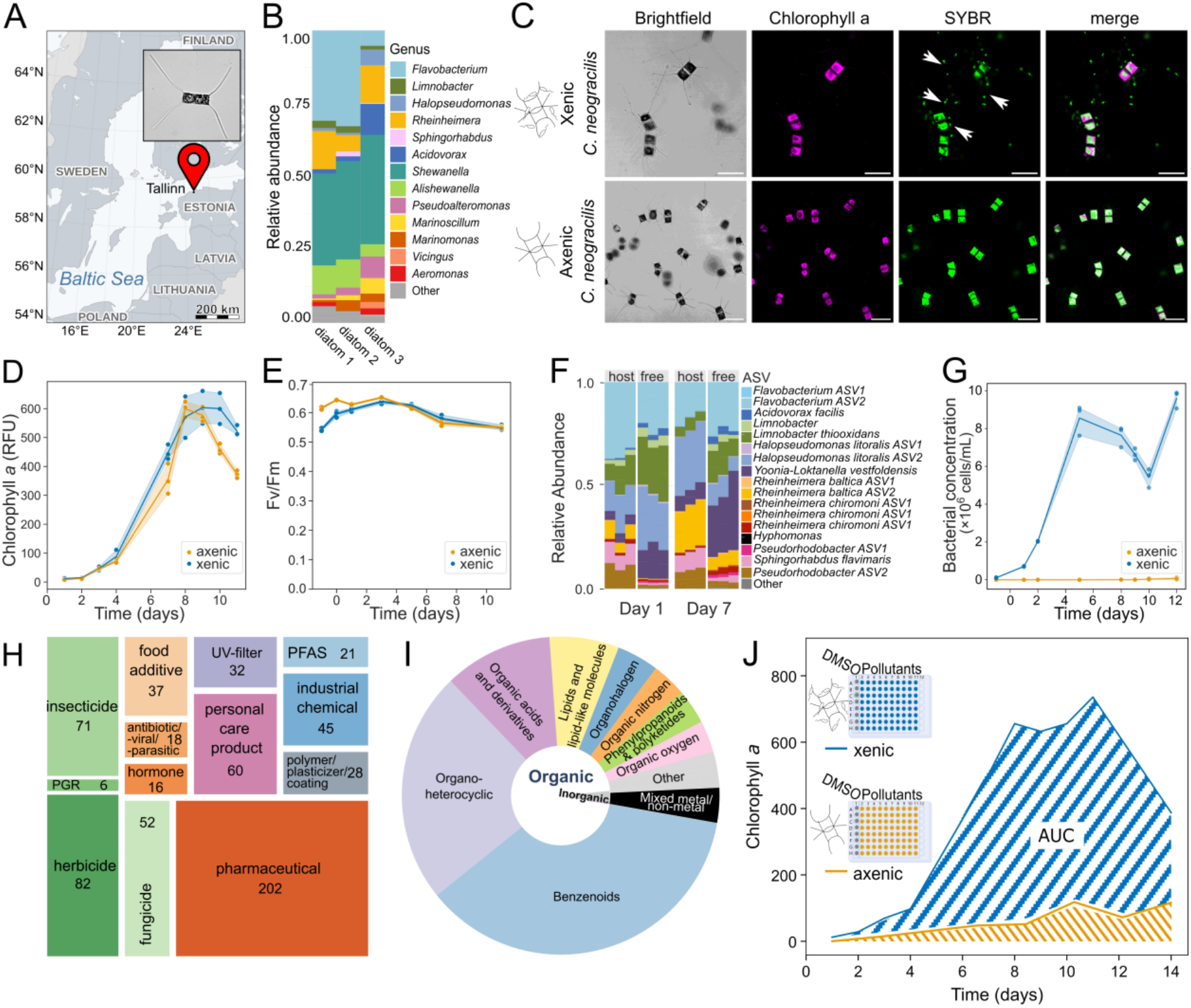
A xenic-axenic screening platform to test the functional role of the diatom-associated microbiome under pollutant stress. A. Single-cell isolation of *Chaetoceros neogracilis* during the TREC expedition in Tallinn, Estonia in June 2023. B. Bacterial genera co-isolated with three *C. neogracilis* cells *in-situ*, identified via 16S V4-V5 rRNA sequencing. C. Confocal microscopy of xenic and axenic *C. neogracilis*. Algal and bacterial DNA are stained with SYBR. White arrows highlight bacterial cells. Scale bar is 20 µm. D. Diatom growth of xenic and axenic *C. neogracilis* over time. Cell abundance was measured via chlorophyll *a* autofluorescence (RFU = Relative Fluorescence Units). E. Physiological assessment of xenic and axenic *C. neogracilis*. Fv/Fm is a measure of maximum quantum yield of photosystem II in the diatom chloroplast, an indication of photosynthetic efficiency. F. The stabilised *C. neogracilis* microbiome in culture over 7 days in host-associated bacteria fraction (host, > 3μm) versus free-living fraction (free, 0.22 - 3μm), n = 3 biological replicates, data individually shown for each timepoint and replicate. G. Bacterial cell density over time in xenic and axenic *C. neogracilis* cultures (n=3). H. Chemical pollutant library (N = 670 compounds) from thirteen different usage classes. PGR = Plant growth regulators. I. Chemical classification of 670 compounds. J. Workflow for pollutant screen to test differential effects of pollutants on xenic versus axenic diatom growth. 96-well plates, each containing a different pollutant (final concentration 1 µM) or DMSO (control) in each well (n = 3) are inoculated with either xenic or axenic *C. neogracilis*, and diatom growth (chlorophyll *a* fluorescence) is measured daily for 14 days and summarised as area under curve (AUC).

Toxicity studies typically investigate only a limited number of compound classes, resulting in a fragmented understanding of their overall environmental impacts (*23*). Instead, we assembled a chemical library of 670 chemically diverse and emerging marine pollutants, spanning thirteen usage classes including agrochemicals, pharmaceuticals, industrial chemicals, personal care products, and food additives (Fig. 1H, Data S1). The library includes benzenoids, organic acids, lipids, and phenylpropanoids, together with organoheterocyclic, organohalogen, organic nitrogen, organic oxygen and inorganic compounds (Fig. 1I, fig. S1F). Most compounds are lipophilic (*n*-octanol-water partition coefficient log K_ow_ between 0 and 5) with low molecular weight (below 500 Da, fig. S1E), properties generally associated with the ability to cross biological membranes (*24*), and commonly found among compounds accumulating in coastal areas impacted by wastewater input (*25*). To determine how bacteria influence microalgal survival under pollutant stress, we exposed xenic and axenic *C. neogracilis* cultures to each compound in our chemical pollutant library at a single nominal concentration of 1 µM, added once at the start of a 2-week exposure. We designed the screen to elicit robust responses and elucidate underlying mechanisms, rather than to replicate environmentally realistic exposure scenarios; the concentration of 1 µM is thus above typical contaminant concentrations in open waters, but lies within the range reported for untreated wastewater (*26*). We monitored chlorophyll *a* autofluorescence for 14 days as a proxy for growth, measuring Area under Curve (AUC) and using the vehicle (DMSO) as a control condition (Fig. 1J). This established a diverse, high-throughput screening platform that allowed us to test the role of the *C. neogracilis* microbiome under pollutant stress.

### Widespread effects of marine pollutants on C. neogracilis growth

In the absence of bacteria, 106 compounds or 16% of the 670 screened compounds killed or significantly inhibited *C. neogracilis* growth (Fig. 2A), with an AUC of 0-5% and 5-75% of the DMSO control AUC, respectively (Fig. 2B, two-sided t-test, Benjamini-Hochberg False Discovery Rate (BH-FDR), q< 0.05). Only 5 of these inhibiting compounds are officially classified as algicides, revealing that off-target toxicity is widespread rather than an exception, consistent with previous reports (*27*). Herbicides contained the highest proportion of lethal compounds (34%, 28 compounds) (Fig. 2B), consistent with their targeting of conserved components of the photosynthetic machinery (*14*). For compounds without well-defined molecular targets in diatoms such as fungicides, insecticides, pharmaceuticals, antibiotics, food additives, personal care products, and industrial chemicals, lethal effects were less frequent (between 4% and 21% lethal compounds per class, Fig. 2B). These compound classes have been reported to affect algal phototaxis, lipid metabolism and respiration, although the underlying molecular mechanisms remain unclear in many cases (*28–30*). On the chemical level, triazines were the most toxic class (11 of 19 tested compounds or 58% being lethal or inhibiting), followed by stilbenes, naphthalenes, phenol ethers, diazines, and organic nitrogen compounds (all >30%; fig. S2M, N). Only one compound, the herbicide simazine, significantly stimulated axenic diatom growth (125-153% of DMSO control growth, q< 0.05) (Fig. 2B, Data S1).

**Figure 2.**
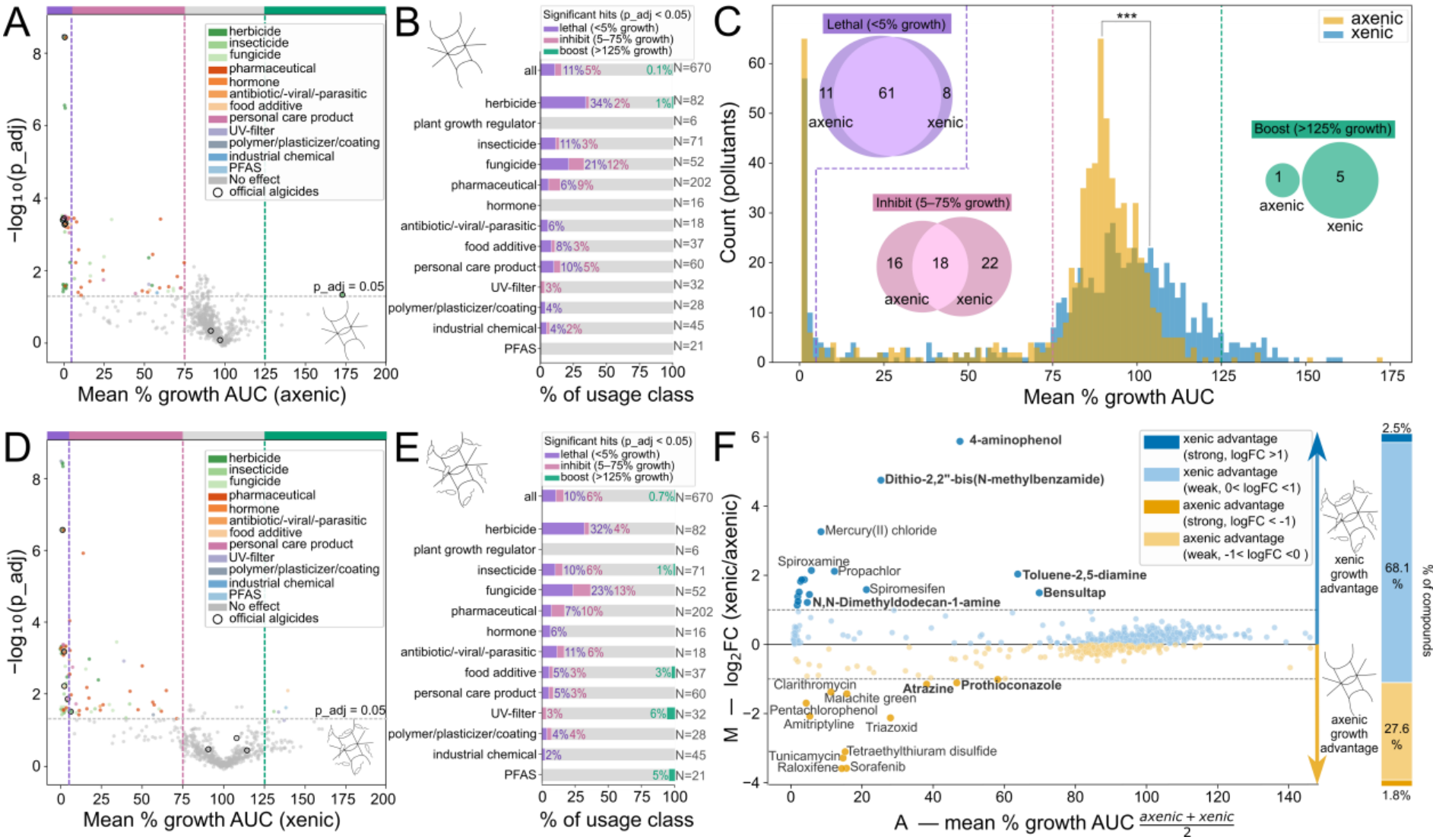
High-throughput pollutant screen on *C. neogracilis* reveals off-target toxicity and differential effects upon presence of associated bacteria. A, D. Mean % growth (Area Under the Curve normalised by DMSO control) of axenic **(A)** or xenic **(D)** diatoms, grown in the presence of 670 marine pollutants. Colours indicate the usage class of each pollutant. Dashed lines show cut-offs at 5% growth (purple line, compound considered lethal), 75% growth (pink line, compound considered inhibitory), and 125% growth (green line, compound considered growth-promoting). Horizontal line indicates significance cut-off (p_adj = 0.05, two-sided t-test followed by Benjamini-Hochberg False Discovery Rate (BH-FDR) correction). **B, E.** % of compounds in each usage class that are lethal (purple), inhibiting (pink), or boosting (green) axenic **(B)** or xenic **(E)** diatom growth. Total number of compounds (N) in each usage class is indicated on the right of each bar. **C.** Histogram of mean % growth for all compounds in xenic (blue) and axenic (orange) diatoms (*** indicates p = 0.0015, non-parametric Mann-Whitney U test to test for differences between xenic and axenic distribution). Overlap of compounds that are significantly lethal (purple), inhibitory (pink), or growth boosting (green) to xenic vs axenic diatoms are shown in Venn diagrams (p_adj = 0.05, BH-FDR). **F.** M-A plot of mean % growth of xenic + axenic diatoms (M-axis) vs log2FC (A-axis). Compounds where xenic diatoms grow better are in blue, and compounds where axenic diatoms grow better are in orange. Compounds with significant logFC (two-sided Welch’s t-test, p<0.05) are shown in bold. Bar graph on the right shows % of compounds that fall into each category (strong/weak xenic advantage, strong/weak axenic advantage; exact binomial test between xenic and axenic, p<0.0001; Wilcoxon signed-rank test between xenic and axenic p<0.0001).

Most compounds that were lethal to axenic diatoms were also lethal to xenic diatoms (61 compounds, Fig. 2C), but the presence of bacteria reversed diatom cell fate in the presence of 19 compounds (11 compounds killing only axenic diatoms, 8 compounds killing only xenic diatoms; Fig. 2C). About half of the compounds inhibiting xenic cultures were also inhibiting axenic ones, and vice-versa (Fig. 2C). Contaminant-induced growth promotion was also more common in xenic cultures, occurring with five compounds compared with only one under axenic conditions (Fig. 2C, D). This may reflect bacterial detoxification and mineralisation of pollutants into nutrients available to diatoms, as observed for nitrogen-containing methylamines (*31*). Significant growth promotion was observed among UV-filters (2/32 compounds), PFAS (1/21 compounds), food additives (1/37 compounds) and insecticides (1/71 compounds; Fig. 2E).

The presence of bacteria strongly altered diatom responses to 29 compounds (4% of the library), either increasing or decreasing growth by more than twofold (logFC (% growth) > 1 or -1), with effects distributed evenly between the two directions (17 and 12 compounds, respectively). For 7 of these compounds, the effect was statistically significant (two-sided Welch’s t-test, p<0.05; bold compounds in Fig. 2F). In the presence of most compounds (71%, 473/670) xenic cultures grew better than axenic cultures (logFC (%growth) > 0, exact binomial test, p<0.0001; Wilcoxon signed-rank test, p<0.0001). This shift reflected a modest but broad protective effect rather than extreme responses, as compounds with logFC (%growth)> 1 or - 1. The observed protective effects align with reports of detoxifying bacteria protecting plants from pesticide and metal pollution (*32*, *33*) and bacteria rescuing the growth of green algae under organic pollutant exposure in artificial microalgae-bacteria consortia (*34*). Conversely, bacteria may exacerbate toxicity through bioactivation, as observed for pesticides and pharmaceuticals in plant and gut microbiomes, respectively (*35*, *36*). Together, these findings show that the *C. neogracilis* microbiome can substantially reshape host responses to environmentally relevant compounds across broad compound classes, and provide strong protection or increased susceptibility to select compounds.

### Key protective taxa have a drastic impact on host survival and physiology under pollutant stress

For further investigation, we selected three compounds for which bacteria significantly improved diatom growth, showing both large effect sizes and high absolute growth (Fig. 2F), hence indicating biologically meaningful microbiome-mediated protection rather than inflated fold changes arising from low growth. We identified 4-aminophenol, the main degradation product of acetaminophen, one of the most widely used analgesic and antipyretic drugs worldwide, and the most consumed pharmaceutical in the Baltic Sea region (> 520,000 kg annual sales) (*37*, *38*); 2,5-toluene-diamine, one of the most common synthetic dyes in hair colour formulations and industrial stains (*39*); and bensultap, a neurotoxic insecticide (*40*). Remarkably, xenic diatoms tolerated a dose of all three compounds more than tenfold higher than axenic diatoms based on IC50 values (p<0.001, Welch’s t-test) (Fig. 3A). The microbiome also modulated pollutant effects on diatom physiology: for all three compounds, diatom maximum photochemical efficiency (Fv/Fm) fell to zero within 24 hours of exposure of axenic diatoms to the compound, whereas xenic diatoms were resistant (4-aminophenol) or able to recover after a brief decrease (after 8 and 12 days for toluene-2,5-diamine and bensultap respectively) (Fig. 3B). Treatment with pollutants did not affect bacterial load in the diatom cultures (fig. S3A).

**Figure 3.**
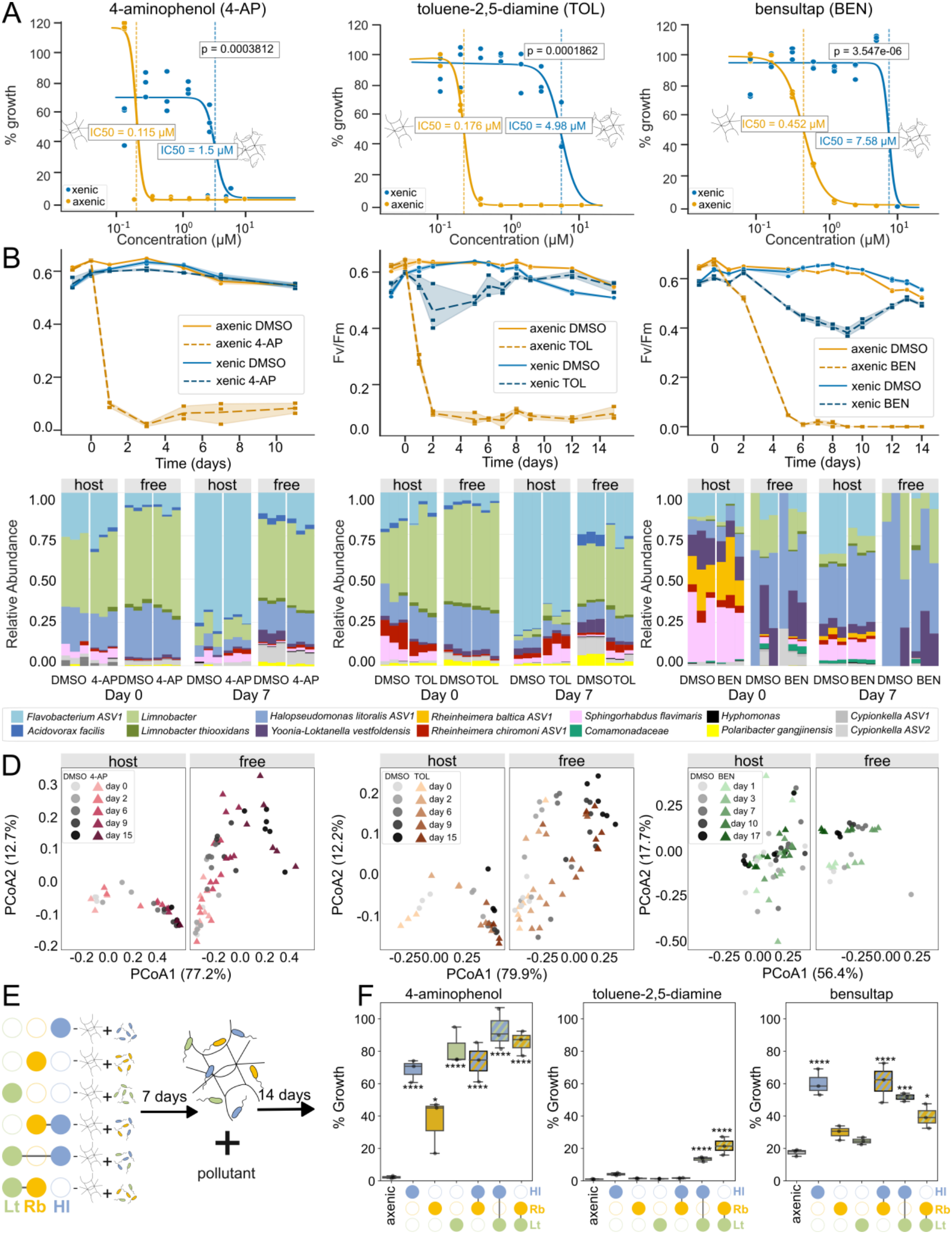
Key bacterial taxa drastically improve diatom survival under pollutant stress. **A.** Dose response curves of xenic (blue) or axenic (orange) *C. neogracilis* grown in increasing concentrations of 4-aminophenol, 2,5-toluene-diamine, or bensultap, derived from chlorophyll *a* growth assays at eight concentrations. IC50 values are specified for each dose-response curve in blue and orange. P-values of Welch’s t-test testing difference between xenic and axenic log10 (IC50) are specified in the upper right corner of each graph. **B.** Maximum quantum yield of Photosystem II (Fv/Fm) of xenic and axenic *C. neogracilis* treated with the three pollutants at 1 µM, or DMSO control (n=3 for all treatments). **C.** Host-associated or free-living bacteria from xenic *C. neogracilis* cultures grown in the presence or absence of the three pollutants at 1 µM over the course of seven days. N = 3 biological replicates, data individually shown for each timepoint and replicate. **D.** PCoA of host-associated or free-living bacteria from xenic *C. neogracilis* cultures grown over time, treated with 4-aminophenol, toluene-2,5-diamine, or bensultap. **E.** Experimental set-up of synthetic community experiments, in which axenic *C. neogracilis* was complemented with different combinations of *Limnobacter thiooxidans (*Lt, green), *Rheinheimera baltica* (Rb, yellow), or *Halopseudomonas litoralis* (Hl, blue). **F.** % growth of *C. neogracilis* complemented with different combinations of bacterial strains, in the presence of the three pollutants at 1 µM. P-values are from one-way ANOVA followed by Dunnett’s test and Tukey’s HSD. P-values: **** <0.0001, ***<0.001, **<0.01, *<0.05, n.s. ≥ 0.05. Pairwise comparisons in fig. S3D.

Notably, no significant changes in microbiome composition were observed upon treatment with each of the three pollutants (Fig. 3C). Instead, time was the driving factor for microbial community shifts, with differences in initial community composition reflecting variation between experimental periods (Fig. 3D). This suggests that the underlying protective mechanism is a property of the native microbiome and does not require substantial changes in community composition.

To investigate which bacteria are responsible for the protective effect, we isolated three of the eleven identified genera (both host-associated and free-living): the gammaproteobacteria *Halopseudomonas litoralis* and *Rheinheimera baltica,* and the betaproteobacterium *Limnobacter thiooxidans* (fig. S3B). These were the only taxa that grew under the culture conditions tested, in line with the low culturability rates for marine bacteria (3/11, ∼27%; (*41*)). While *R. baltica* and *L. thiooxidans* are known to associate with diatoms, *H. litoralis* has only been found with other microalgae such as chlorophytes (*42–44*). We assembled synthetic communities composed of combinations of each bacterial isolate plus the axenic diatom host, allowed them to acclimate for a week, then exposed them to 4-aminophenol, toluene-2,5-diamine, and bensultap (Fig. 3E). *H. litoralis* and *L. thiooxidans* significantly rescued diatom growth in the presence of 4-aminophenol by 70 – 80%, and communities containing both bacterial strains displayed a cumulative effect, while *R. baltica* rescued diatom growth by only 40% (Fig. 3F; for pairwise comparisons see fig. S3D). While none of the single bacterial strains rescued diatom growth when exposed to toluene-2,5-diamine, combinations of *L. thiooxidans* with either *R. baltica* or *H. litoralis* were able to restore growth by 20%. Lastly, only synthetic communities containing *H. litoralis* were able to significantly rescue *C. neogracilis* growth from the effect of bensultap. Our results thus show that simplified synthetic communities can effectively recapitulate the protective phenotype observed in complex microbiomes.

### Strain-specific bacterial degradation of 4-aminophenol

Microbial degradation of acetaminophen produces 4-aminophenol, which is highly toxic to aquatic life (*45*, *46*) and accumulates in wastewater treatment plants at concentrations of up to 109 nM due to a metabolic bottleneck (*47*). This highlights the environmental relevance of 4-aminophenol, prompting us to investigate strain-specific mechanisms of bacterial protection against 4-aminophenol. *H. litoralis* and *L. thiooxidans* rescued growth (Fig. 3F) and photosynthetic efficiency (Fv/Fm, fig. S3E) of *C. neogracilis* cultures grown with 4-aminophenol, while *R. baltica* did not. We thus hypothesised that *H. litoralis* and *L. thiooxidans* may either provide a general health-boosting effect, as reported in some plant-root systems (*33*); biotransform 4-aminophenol, thereby removing it from the medium; or bioaccumulate the compound and shield diatoms from exposure. Since microbiome presence alone did not increase diatom growth or photosynthetic efficiency in a non-stressed culture (Fig. 1 D, E), we considered a general health-boosting effect unlikely. We therefore focused on testing bacterial biotransformation or bioaccumulation. Neither of the three tested bacterial strains showed increased net growth in the presence of 0.5, 1 or 2 μM 4-aminophenol (fig. S3C), suggesting that the compound is neither enhancing nor toxic to bacterial growth under the tested culture conditions. This is consistent with the absence of significant shifts in microbiome composition following 4-aminophenol exposure (Fig. 3C).

Quantitative mass spectrometry analysis (fig. S4A, B) revealed that 4-aminophenol was no longer detectable after 24 hours in monocultures of *H. litoralis* and *L. thiooxidans*, but remained detectable in abiotic conditions and in *R. baltica* cultures (Fig. 4A). To test for bioaccumulation, we separated cellular and extracellular matrix (media) components of the bacterial cultures, quantified 4-aminophenol in whole cultures and cell-free supernatants, and inferred 4-aminophenol concentrations in the cell fraction by difference as previously described (*48*). Comparing 4-aminophenol levels in extracellular media vs. cells after 24 hours of exposure, we observed no bioaccumulation of the compound in either of the three bacterial strains (fig. S4C), consistent with its low lipophilicity (logK_ow_ = 0.04) (*49*, *50*). This suggests that 4-aminophenol is not retained in the particulate fraction, and that the bacterial strains are chemically modifying or degrading 4-aminophenol rather than bioaccumulating or physically trapping it in a biofilm.

**Figure 4.**
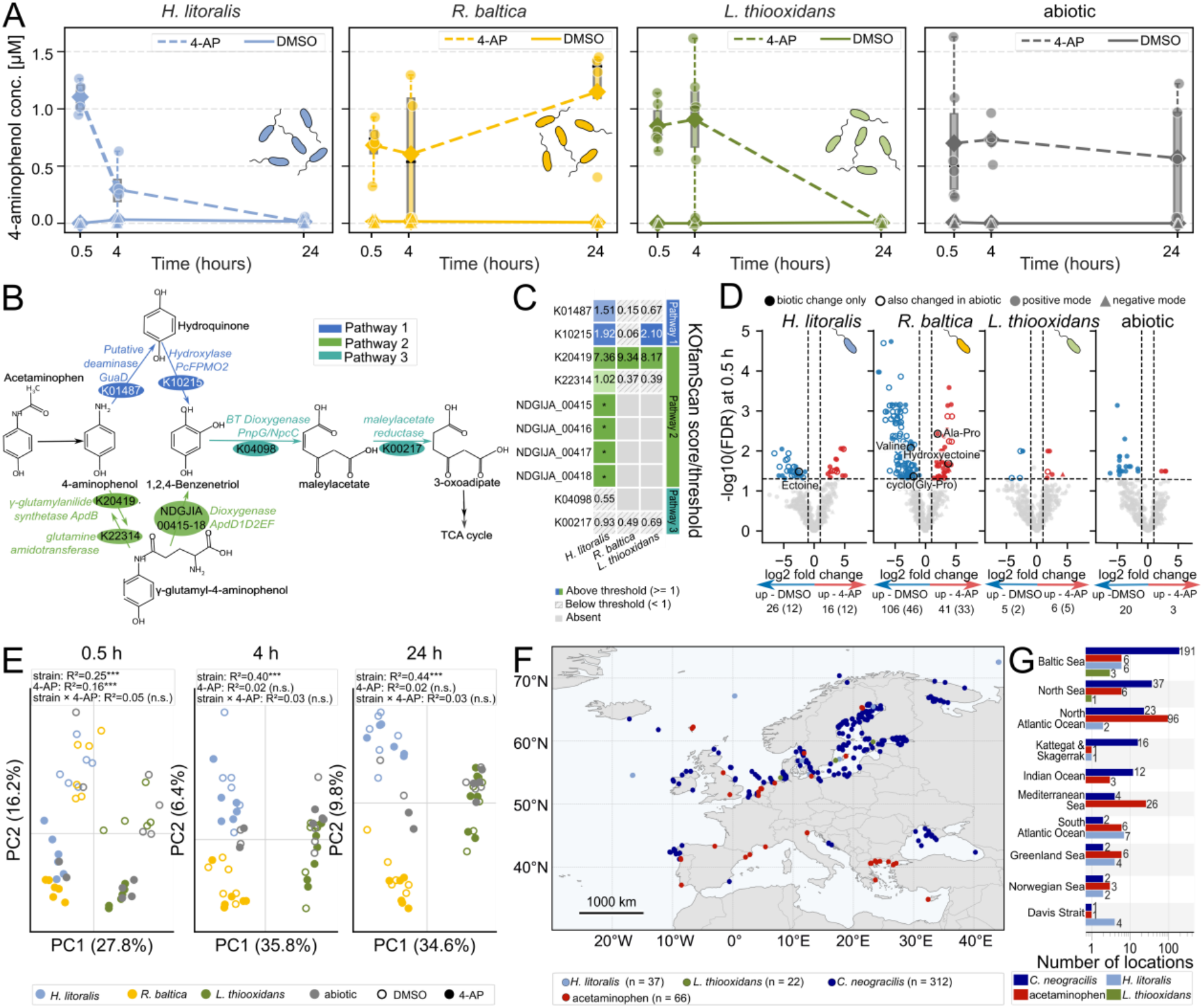
Bacteria isolated from *C. neogracilis* degrade 4-aminophenol. **A.** 4-aminophenol concentrations in whole bacterial cultures (cells and medium) over 24 hours, quantified by LC-MS/MS using the calibration curve in (A) (n=6). **B.** Known bacterial 4-aminophenol degradation pathways. Key enzymes are highlighted in blue (pathway 1), green (pathway 2, part of the *apdBCD1D2EF* gene cluster (*51*)), and turquoise (pathway 3). KEGG-orthologs for each enzyme are shown in bubbles. **C.** Annotation of genomes of *H. litoralis, R. baltica* or *L. thiooxidans* with candidate KEGG Orthologs (KOs) of enzymes involved with known 4-aminophenol degradation pathways from (C). A KO was deemed present in the genome when its confidence score was above the KofamScan default threshold (high confidence, coloured blocks) or, if the score was below the threshold but the KO was present more than once and the corresponding E-value was statistically significant (<0.01) (striped blocks). * indicates unknown KOs or the absence of KEGG annotations; however, the enzymes were considered present based on the identification of the complete *apdBCD1D2EF* gene cluster in the genome. **D.** Volcano plots of metabolite features in bacterial cultures and abiotic control treated with 4-aminophenol (1 µM) or DMSO, 0.5 hours after treatment. Features were acquired by untargeted LC-QTOF-MS in positive (circles) and negative (triangles) ionisation mode (n = 6). Features significantly higher in 4-aminophenol (red) or DMSO (blue) were identified by Welch’s t-test (BH-FDR < 0.05, |log2 fold change| ≥ 1; dashed lines). Filled symbols mark features that changed only in the presence of bacteria; empty symbols mark features that also changed in the same direction in abiotic controls. Numbers below plots indicate the total of significantly changed features, with the number changing only in the presence of bacteria in brackets. Labels show putative annotations based on accurate mass (≤ 10 ppm; MSI level 3). **E.** Principal component analysis (PCA) of metabolic profiles of bacterial cultures and abiotic control exposed to 4-aminophenol (filled symbols) or DMSO (empty symbols) at 0.5, 4, and 24 hours. Positive and negative ionisation mode features were combined; data were PQN-normalised, log2-transformed and Pareto-scaled. Percentages give the variance explained by each principal component. Strain and treatment effects were tested by two-way PERMANOVA (Euclidean distance, 999 permutations) on bacterial cultures only (R² = fraction of variation explained; full statistics in Data S3). *** indicates p=0.001; n.s. = not significant. **F.** European distribution of *Chaetoceros neogracilis* (dark blue) derived from the Ocean Barcode Atlas (OBA) and the Ocean Biodiversity Information System (OBIS) (*59*), overlaid with distributions of *H. litoralis* (light blue) *and L. thiooxidans* (green), derived from the Ocean Microbiomics Database (OMD) (*62*), and detection of acetaminophen in surface waters derived from various national databases and studies (red; Data S4). **G.** Sea regions with both *C. neogracilis* and acetaminophen records. For each sea region, bars show the number of locations with *C. neogracilis* (Ocean Gene Atlas, OBIS), paracetamol detections, *H. litoralis* and *L. thiooxidans* (OMD).

In degradation pathways of acetaminophen identified in soil and sewage bacteria (*47*, *51*), acetaminophen is first hydrolysed to 4-aminophenol, which can be converted to 1,2,4-benzenetriol in two ways (Fig. 4B). In Pathway 1, a putative deaminase (GuaD, K01487) converts 4-aminophenol to hydroquinone, which the monooxygenase PcFPMO2 (K10215) then hydroxylates to benzenetriol. In Pathway 2, ApdB (K20419) glutamylates 4-aminophenol, and the multi-subunit dioxygenase ApdD1D2EF converts the product to benzenetriol. Then, in Pathway 3, benzenetriol-1,2-dioxygenase (PnpG/NpcC, K04098) cleaves the benzenetriol ring to form maleylacetate, and maleylacetate reductase (PnpF, K00217) reduces it to 3-oxoadipate, which enters the TCA cycle. All enzymes downstream of 4-aminophenol except for ApdB are rare in wastewater treatment plants, resulting in accumulation of 4-aminophenol (*47*). None of these enzymes is specific to acetaminophen degradation; they are associated with the degradation of aniline and benzoates, biosynthesis of amino acids and glucosinolate, and purine metabolism (*52–56*).

To identify putative enzymes responsible for the observed 4-aminophenol degradation in protective bacteria, we sequenced the genomes of all three isolates and queried them for KEGG Orthologs (KOs) associated with the known 4-aminophenol degradation pathways. *R. baltica* lacked high-confidence orthologs (confidence score above KofamScan default threshold) of all known 4-aminophenol degrading enzymes except for a putative ApdB (K20419, pathway 2, Fig. 4C), consistent with the strain’s weak protective effect in our synthetic community experiments. The *H. litoralis* genome encoded above-threshold orthologs of both pathway-1 enzymes (GuaD, K01487; PcFPMO2, K10215), as well as the complete *apdBCD1D2EF* gene cluster associated with pathway 2 (ApdB, K20419; locus tags NDGIJA_00413-NDGIJA-00418), which is highly conserved among *Pseudomonas* strains capable of acetaminophen degradation (*51*). Each cluster protein shared 71-96% identity with its *Pseudomonas* counterpart (Data S2). Neither pathway-3 KO (PnpG/NpcC K04098, PnpF K00217) passed the KofamScan threshold in *H. litoralis*, but candidates for both steps are present: NDGIJA_00454 is more similar to a catechol 1,2-dioxygenase (87% identity) than to PnpG itself (29% identity), and NDGIJA_02324/NDGIJA_04274 encode iron-containing alcohol dehydrogenases with ∼32% identity to PnpF. We therefore hypothesise that 1,2,4-Benzenetriol (BT) degradation proceeds via homologs of, rather than orthologs of, BT-dioxygenase (K04098) and maleylacetate reductase (K00217; Data S2). *L. thiooxidans* contained a weaker ApdB candidate (26%) and two PcFPMO2-like monooxygenases (K10215, 52-58% identity to *Pseudomonas* homologues; Data S2), and an additional phenol 2-monooxygenase (MFAPPK_02490) that could plausibly perform the hydroquinone hydroxylation. Together, this suggests that *H. litoralis* could have the genomic potential for a complete 4-aminophenol degradation pathway, consistent with related pathways described in *Pseudomonas* (*57*) and *Burkholderia* (*58*). By contrast, *L. thiooxidans* appears to encode only part of the pathway and may rely on alternative monooxygenases or dioxygenases.

Overall, these findings identify a marine bacterium with the genomic potential to degrade 4-aminophenol, a known bottleneck in acetaminophen degradation (*47*), expanding the known distribution of this capability beyond terrestrial and sewage-associated bacteria into the marine environment. The observed 4-aminophenol degradation may primarily provide a detoxification benefit rather than a nutritional one, with bacteria degrading the compound to reduce metabolic stress. Alternatively, other community members may degrade 4-aminophenol and share this niche, preventing either strain from becoming dominant. In addition, the high carbon concentration of the growth medium may have masked any nutritional benefit, as bacteria had little incentive to use 4-aminophenol as a carbon source.

To identify potential 4-aminophenol degradation products resulting from these pathways, we conducted untargeted metabolomics on bacterial cultures exposed to 4-aminophenol over 24 hours (Fig. 4D). At 0.5 hours after 4-aminophenol addition, 16, 41, and 6 molecular features were significantly more abundant in 4-aminophenol treated compared to the DMSO-treated cultures of *H. litoralis, R. baltica,* and *L. thiooxidans*, respectively (Welch’s t-test, FDR<0.05, |log2FC| ≥ 1, n=6, Fig. 4D). Of these, 12, 33, and 5 features were not elevated in abiotic controls and thus represent candidate products of bacterial 4-aminophenol transformation. However, none of these features could be assigned to known intermediates of 4-aminophenol degradation based on accurate mass matching. This suggests that the pathway intermediates were below the detection limit, rapidly consumed in subsequent metabolic steps, or insufficiently retained under the chromatographic conditions used.

Beyond these candidate products, we assessed whether 4-aminophenol affected the overall bacterial metabolome and whether the metabolic response differed between strains. Strain identity was the dominant source of metabolome variation, explaining 25% of the variation at 0.5 h and 40% and 44% at 4h and 24h (Fig. 4E, two-way PERMANOVA, p = 0.001 for all), with 45-71% of features differing between strains (two-way ANOVA, FDR < 0.05) (Data S3). The metabolomes of *H. litoralis* and *R. baltica* clustered separately from those of *L. thiooxidans* and the abiotic control, consistent with the closer taxonomic relationship between the former two strains (Fig. 4E). 4-aminophenol only had an effect at 0.5, where it explained 16% of the variation (p = 0.001). At 4 h and 24 h, 4-aminophenol-treated and control metabolomes were indistinguishable in all three strains (R² = 2%, p > 0.15; fig. S4D). This suggests that the bacterial metabolic response to 4-aminophenol occurs rapidly after exposure rather than through a delayed response, and that 4-aminophenol does not substantially perturb bacterial metabolism at the tested concentrations, in agreement with the absence of a growth phenotype (fig. S3C). Alternatively, it could reflect relatively small metabolic changes compared with the rich medium background. Further, the strain × treatment interaction was not significant at any timepoint (p ≥ 0.07), indicating that all strain metabolomes responded similarly to 4-aminophenol. Despite differences in their capacity to degrade 4-aminophenol, degradation at 1 µM thus did not appear to substantially alter the global bacterial metabolome.

To assess whether bacterial 4-aminophenol degradation could protect *C. neogracilis* diatoms in natural marine environments, we mapped the global distributions of *C. neogracilis* (Ocean Barcode Atlas, OBA, and Ocean Biodiversity Information System, OBIS (*59*)), the two 4-aminophenol-degrading bacterial isolates (Ocean Microbiomics Database, OMD (*60*)), and reported detections of acetaminophen, the precursor of 4-aminophenol (Fig. 4F, fig. S4E, Data S4). *C. neogracilis* and acetaminophen co-occurred across ten sea regions (Fig. 4G), suggesting that *C. neogracilis* may encounter 4-aminophenol in its natural environment. In the Baltic Sea, where acetaminophen was detected at 6 sites, *C. neogracilis* co-occurred with both bacteria (Fig. 4G), which aligns with our *C. neogracilis* culture and microbiome sampled in the Baltic Sea (Fig. 1A). *L. thiooxidans* was largely restricted to the Baltic Sea, whereas *H. litoralis* also occurred in polar regions (fig. S4E). Both bacteria were often found close to *C. neogracilis:* about two thirds of *H. litoralis* locations (68%, 45/66) and *L. thiooxidans* locations *(67%,* 4/6) had a *C. neogracilis* record within 50 km. Across all OMD sampling locations, this was the case for only 25% of locations (108/331; fig. S4F). Thus, *H. litoralis* and *L. thiooxidans* were found within 50 km of *C. neogracilis* approximately 2.7 times more frequently than expected based on the overall distribution of OMD sampling locations. These distributions suggest that *C. neogracilis*, acetaminophen, and both 4-aminophenol-degrading bacteria overlap in the environment, consistent with a potential protective interaction in nature.

To investigate the global distribution of 4-aminophenol degrading genes, we mapped the eight 4-aminophenol degrading genes from the *apdBCD1D2EF* gene cluster (*51*) derived from *H. litoralis* using *Tara Oceans* data (*61*) (fig. S4E). These genes occurred across all major oceans and generally co-occurred, with only three sampling locations lacking one gene. Their distributions also overlapped with those of *C. neogracilis* and acetaminophen (fig. S4E). Areas where *C. neogracilis* and acetaminophen co-occur but the identified degrading bacteria are absent, such as near Porto, Portugal, may warrant further investigation to determine whether reduced degradation potential leads to greater pollutant exposure. Overall, these findings reveal bacterial 4-aminophenol degradation as a potential mechanism of diatom protection and suggest that this interaction may occur in natural marine environments.

### Bacterial bioremediation as an emergent, ecosystem-scale determinant of phytoplankton fate

In this study, we demonstrate that bacteria can dramatically reshape how microalgae respond to chemical pollutant stress, revealing an underappreciated function of bacterial symbionts in polluted oceans. By screening 670 compounds representing thirteen compound usage classes, we show that diatom vulnerability extends far beyond compounds designed to control algal growth, highlighting the need to include phytoplankton and their microbiomes in regulatory ecotoxicology, and to recognise marine primary producers as essential ecosystem services worthy of protection, alongside fisheries or coral reefs (*63*). More broadly, our results identify bacterial bioremediation as a key functional dimension of diatom-bacteria symbiosis, alongside nutritional or defensive symbioses, in shaping host fate. As chemical pollution intensifies, diatoms with greater symbiotic capacity - the ability to recruit, maintain, and benefit from bacterial partners (*10*) - may be better equipped to survive pollutants, positioning pollutant resistance as an emerging axis of selection on algae-microbiome interactions.

At the ecosystem scale, pollutant stress suppresses phytoplankton primary production, and disrupts bacteria-phytoplankton coupling in the microbial loop (*64*). Whether detoxifying bacteria buffer this disruption in natural communities, and whether microalgae can actively recruit pollutant-degrading bacteria under stress, as observed in plant roots (*65*), remain important questions. Bacterial bioremediation thus emerges here as a determinant of phytoplankton survival. Our findings underscore the importance of considering chemical pollution as an abiotic factor in microbial ecology, and highlight the need for microbiome-aware toxicity research (*66*) that accounts for host-associated bacteria as key determinants of toxicity.

## Acknowledgements

We thank Kerstin Putzker from the EMBL Chemical Biology Core Facility for assembling the chemical pollutant library. We thank Lautaro Gandara for providing a list of selected priority pollutants for the pollutant library. We thank Nora Mastrorilli, Bartosz Bartmanski, Nicolai Karcher, and Roberto Olayo Alarcon for help with statistical analysis of the pollutant screen data. We thank Gabriela Gastélum Urbina for advice on bacterial isolations and synthetic communities. We thank Florian Tesson for his help with mapping bacterial genomes and their co-occurrence with *C. neogracilis.* We thank the TREC consortium, the Tara Europa team, the TREC core partners of EMBL, the Tara Ocean Foundation, and the European Marine Biological Resource Centre (EMBRC) for their commitment to making the TREC-Tara Europa Expedition possible, including the TREC Management and Operation Team for field permits and logistics. We acknowledge services provided by the GeneCore, Mobile Laboratories Core Facility, Advanced Light Microscopy Facility, Microbial Automation and Culturomics Core Facility, and Flow Cytometry Core Facility of the European Molecular Biology Laboratory. We also thank the EMBL IT Services staff for managing and provision of access to the HPC resources.

## Author contributions

Conceptualization: SMZ, VP, RJ, MZ, FV

Methodology: SMZ, VP, RJ, MZ, FV

Investigation: SMZ, VP, RJ, KM, LP, TB, SBV

Visualisation: SMZ

Funding acquisition: MZ-K, MZ, FV

Project administration: SMZ, FV

Supervision: MZ-K, MZ, FV

Writing – original draft: SMZ, FV

Writing – review & editing: SMZ, VP, SBV, MZ-K, MZ, FV

## Generative AI and AI-assisted technologies

During the preparation of this work, the authors used Claude (Opus 5.5, Medium) to assist with writing code, and to improve syntax and flow in writing. After using this tool, the authors reviewed and edited the content as needed and take full responsibility for the content of the publication.

## Data and materials availability

The diatom cultures used in this study are available from the Roscoff Culture Collection (RCC). Sequencing data will be deposited at the European Nucleotide Archive. Analysis code will be available on Github. Metabolomics data will be deposited on MetaboLights. Sequencing and flow cytometry data will be available on Dryad.

## List of supplementary materials

- Materials and Methods
- Figs. S1 to S4
- Table S1
- Data S1: summary of pollutant screen results (xenic, axenic *C. neogracilis,* 670 compounds)
- Data S2: Identified KEGG Orthologues in genomes of bacteria isolated from *C. neogracilis*
- Data S3: Statistical summary of effects of strain and 4-aminophenol on the bacterial metabolome (untargeted metabolomics)
- Data S4: Acetaminophen detection in surface waters

