## Supplementary data for "Host-associated bacteria modulate microalgal resilience across the pollutant chemical space"

*Corresponding author: michael.zimmermann@embl.de, flora.vincent@embl.de


**The PDF file includes:**

Materials and Methods

Figs. S1 to S4

Table S1

**Other Supplementary Materials for this manuscript include the following:**

**Data S1**: summary of pollutant screen results (xenic, axenic *C. neogracilis,* 670 compounds)

**Data S2**: Identified KEGG Orthologues in genomes of bacteria isolated from *C. neogracilis*

**Data S3**: Statistical summary of effects of strain and 4-aminophenol on the bacterial metabolome (untargeted metabolomics)

**Data S4**: Acetaminophen detection in surface waters

### Materials & Methods

#### C. neogracilis *isolation, genotyping, culturing and axenisation*

*C. neogracilis* was isolated on $27^{th}$ June 2023 from Tallinn, Estonia (TREC station 57A, 59°27'03.6"N 24°47'17.2"E, SAMEA117117555), as part of the TREC expedition, through an image-based cell sorting method, as described previously (*67*). Briefly, surface seawater samples were collected using a 20 µm net tow, and filtered over a 200 µm sieve to obtain organisms between 20-200 µm. Using the COPAS Vision 500 (UnionBiometrica), single cells of *C. neogracilis* were sorted gated on a combination of chlorophyll *a* and cell size, into a 96-well plate containing 0.22 µm filtered sea water enriched with F/25 and 0.1705 g/L of sodium metasilicate as described previously (*68*). Back in the lab, *C. neogracilis (*Xenic: RCC12807, Axenic: RCC12808) was cultured in F/2 medium enriched with silica in artificial seawater with reduced salinity (6 ppt), at 15 °C and 50 Lux with a 12-hour day/night cycle, and resuspended in fresh media weekly to biweekly. To genotype the culture, we isolated DNA using the NucleoSpin DNA extraction kit (Macherey-Nagel), PCR amplified the 18S and 28S sequences using universal 18S and 28S primers (*69*, *70*), Sanger-sequenced the PCR products and conducted BLAST alignments. Raw sequencing data will be deposited at the European Nucleotide Archive, and accession numbers will be provided before publication.

To axenise *C. neogracilis*, diatom cultures were incubated in a mix of antibiotics (50 µg/mL streptomycin, 65 ug/mL gentamycin, 20 µg/mL ciprofloxacin, 2.2 µg/mL chloramphenicol, and 100 µg/mL ampicillin). After 48 hours, we transferred 50 µL of antibiotic-treated culture into 2 mL fresh, antibiotic-free medium. Cultures were allowed to grow for 14 days, then checked for the presence of bacteria by SYBR-staining (SYBR Green I nucleic acid gel stain (Invitrogen), 0.125% (v/v)) and confocal microscopy (Zeiss LSM 900). To maintain the culture axenic, we maintained a 20 ml stock axenic culture with antibiotics. To obtain antibiotic-free cultures for experiments, we inoculated 500 µL stock culture into antibiotic-free medium and grew to acclimate for 7 days. Every 8 – 12 weeks, we checked for bacteria via confocal microscopy to ensure axenicity.

#### Characterising the *in-situ* single-cell *C. neogracilis* microbiome

In parallel to isolating *C. neogracilis* for lab cultures, single cells of *C. neogracilis* were simultaneously sorted into a 96-well plate containing lysis buffer to be used for genotyping bacterial and eukaryotic isolates. 16S and 18S ribosomal DNA were amplified using the universal permissive JEDI primers, amplicon sequenced, and processed into Amplicon Sequence Variants (ASVs) using nf-core/ampliseq and DADA2 as described previously (*67*) and analysed using the R phyloseq package (*71*). Raw sequencing data will be deposited at the European Nucleotide Archive, and accession numbers will be provided before publication. ASV tables, sequences, taxonomy, metadata and analysis code will be made available at Dryad and GitHub before publication.

#### *Chlorophyll fluorescence growth assays*

To conduct chlorophyll *a* growth assays, *C. neogracilis* cell density was determined using a Coulter Z2 (Beckman Coulter Ltd.), and diatoms were diluted to 10 000 cells/mL. 96-well plates were inoculated with 100 µL culture per well. For pollutant experiments, DMSO or pollutants dissolved in DMSO at appropriate concentrations (10 µM – 0.001 µM) were added to the culture, to a final volume of 100 µL culture per well. With the exception of dose response curve experiments, the final concentrations of DMSO never exceed 0.01% (v/v), a concentration considered non-toxic to diatoms and non-permeabilising to biological membranes (*72*, *73*). The plates were sealed with parafilm and incubated in a day/night incubator at 150 Lux at 15 °C. Chlorophyll *a* fluorescence (excitation: 488 nm, emission: 680 nm) was measured daily at consistent time points using a BioTek Synergy H1 (Agilent) with a Spinnaker Microplate Mover (ThermoFisher Scientfic).

#### Marine Chemical Pollutant Library assembly and screen

We assembled a compound library containing 670 priority marine pollutants, spanning pesticides, pharmaceuticals, food additives, antibiotics, synthetic hormones, UV-blockers, personal care products, industrial chemicals, shipping discharges, heavy metals, PFAS and tyre wear discharges, combining 198 compounds from the precision tox library (*74*) with 472 additional selected compounds (**Data S1**). We used Classyfire (*75*) to chemically classify the compounds in the library according to Kingdom, Superclass, Class and Subclass (Fig. 1I, fig. S1F).

For the pollutant screen, the EMBL Chemical Biology Core Facility dissolved pollutants in DMSO (10 mM stock) and aliquoted them in 96-well plates for a final concentration of 1 µM (0.01% (v/v) DMSO) (*72*, *73*). In each plate, column 1 was aliquoted with DMSO control, and columns 2 – 12 were aliquoted with pollutants. The plates were stored at -20 °C until used. To set up the screens, diatoms were diluted to 10 000 cells/mL, and added to the thawed plates, 100 µL into each well. The plates were incubated and measured as described above.

A total of 54 plates, each containing a different pollutant (final concentration 1 µM) or DMSO (control) in each well were inoculated with either xenic or axenic *C. neogracilis*, n=3 per pollutant. Diatoms were grown for 14 days and chlorophyll *a* fluorescence was measured daily (fig. S2A). The area under curve (AUC) was calculated as a measure of diatom growth (fig. S2B, C) and data was plotted and analysed in Python (version 3.10.9). For quality control, correlation plots of % growth for three replicates, (fig. S2D), AUC of DMSO control per replicate or row (fig. S2E, H), and AUC of all wells per column and row (fig. S2F, G) were plotted.

Effects of pollutants on diatom growth per usage class (Fig. 2A, B, E, F), compound superclass (fig. S2 J, K, L), or compound class (fig. S2 M, N) were plotted. Total number of compounds that were lethal, inhibitory, boosting, or had no effect on either xenic or axenic growth were counted (fig. S2I, Fig. 2C).

##### ***Dose response assays***

Exponentially growing *C. neogracilis* cultures were diluted to 10 000 cells/mL and dispensed into sterile 96-well plates at a final volume of 100 µL, with one plate for xenic and one for axenic *C. neogracilis.* Twofold serial dilutions of 4-aminophenol, toluene-2,5-diamine, or bensultap dissolved in DMSO (10 mM), or DMSO as vehicle control, were made down the plate, resulting in a final volume of 100 µL per well and eight pollutant concentrations from 10 µM to 0.078 uM (10, 5, 2.5, 1.25, 0.625, 0.3125, 0.156 and 0.078 µM, n = 3 biological replicates). Plates were sealed with parafilm and incubated under culture conditions above. Growth was tracked as chlorophyll *a* fluorescence using a BioTek Synergy H1 (Agilent) as described above, measuring daily for 12-14 days.

For each well, % growth was calculated as described above. Dose response data were fitted separately to the xenic and axenic data using a four-parameter logistic (4PL) model (*76*). For statistical comparison, a separate 4PL curve was fitted to each biological replicate (n=3), and the resulting $IC_{50}$ values were $\log_{10}$-transformed. Mean $\log_{10}(IC_{50})$ was compared between axenic and xenic cultures with a two-sided Welch’s t-test ($\alpha=0.05$). Curves shown in figures were fitted to pooled data from all replicates for visualisation only. All analyses were done in Python (version 3.10.9) with NumPy, SciPy, pandas, Matplotlib and seaborn.

##### ***Diatom photosynthetic efficiency (Fv/Fm)***

Maximum quantum yield of photosystem II (Fv/Fm) was measured daily using a Water-PAM-II chlorophyll fluorometer (Heinz Walz GmbH) at consistent time points. Diatom cultures were dark-adapted for 15 minutes at room temperature prior to measurement to ensure complete oxidation of PSII reaction centres. Minimum fluorescence ($F_0$) was determined using the instrument's weak modulated measuring light, after which a saturating pulse was applied to obtain maximum fluorescence ($F_m$). Variable fluorescence ($F_v$) was calculated as $F_m - F_0$, and the maximum quantum yield of PSII was calculated as $F_v/F_m = (F_m - F_0)/F_m$. Measurements were performed on three independent biological replicates. Instrument settings, including measuring light intensity and saturation pulse parameters, were kept constant throughout the experiment according to the manufacturer's recommendations.

##### ***Bacterial cell density counts***

To measure bacterial cell density in diatom cultures, a 200 µL aliquot of culture was fixed in 0.5% glutaraldehyde for 1 hour at 4 °C, and frozen at -20 °C. For measurement, samples were first thawed and centrifuged in a table-top mini centrifuge (5,500 rpm / 2,000 xg). 198 µL were aliquoted into V-bottom 96-well plates (Eppendorf) and incubated with SYBR Green I nucleic acid gel stain (Invitrogen; 2 µL of 10 000x stock, 1 % (v/v)) for 5 minutes. Bacterial counts were then performed on a Cytek Aurora Flow cytometer (Cytek Biosciences). Samples were measured in triplicates with the blue laser (excitation 497 nm, emission 520 nm, flow-rate = Low, analysed volume = 10 – 50 µL), with one PBS wash in between each well triplicate to prevent carry-over. Gates were set up using stained *E. coli* as positive controls, and using size and fluorescence parameters. Data was exported as csv and analysed in Python (version 3.10.9) and data and code will be made available at Dryad.

##### ***16S metabarcoding of diatom microbiome***

10 mL of *C. neogracilis* cultures were filtered on 3 µm polycarbonate membrane filters (Isopore, 47 mm), then flow-through was filtered again on 0.2 µm polycarbonate membrane

filters (Isopore). Filters were snap-frozen in liquid N2 and stored at -70 ºC until further processing.

DNA from bulk samples from the experiments to elucidate initial *C. neogracilis* bacterial community composition was extracted using the DNeasy PowerWater Kit (Qiagen). DNA from cultures treated with 4-aminophenol, toluene-2,5-diamine or bensultap was extracted using the Quick-DNA/RNA Microprep Plus Kit (Zymo). Samples from cultures treated with 4-aminophenol or toluene-2,5-diamine were then sequenced using 16S amplicon sequencing. Briefly, samples were aliquoted in 96-well plates and PCR amplified in two rounds, the first one being for amplification with JEDI primers (*67*), and the second one being for addition of barcoding ends for amplicon sequencing. Samples were pooled, and amplicon sequencing was performed by the EMBL Genomics Core Facility (GeneCore). Samples from cultures treated with bensultap were sequenced using PacBio longread sequencing. Briefly, samples were aliquoted in 96-well plates and PCR amplified with well-specific barcoded primer sets. After quality control with Qubit (Thermo Fischer Scientific) and Bioanalyzer (Agilent), 20 ng of each sample was pooled together. PacBio long-read sequencing was performed by EMBL GeneCore. Samples were processed and taxonomically annotated using the nf-core nextflow pipeline and DADA2 (*77*) and analysed using the R phyloseq package (*71*). Raw 16S rRNA gene amplicon reads are available at the European Nucleotide Archive under project accession PRJEBxxxxx. ASV tables, sequences, taxonomy, metadata and analysis code will be made available at Dryad and GitHub before publication.

##### ***Bacterial isolations and culturing***

*C. neogracilis* cultures were serially diluted ($10^{-1}$, $10^{-2}$, $10^{-3}$, $10^{-4}$ in F/2 medium) and 100 µL aliquots were spread-plated onto Marine Broth Agar (37.4 g/L marine broth 2216 (Millipore), 15 g/L bacterial agar, in $H_2O$) or Peptone-Yeast Agar (5 g/L peptone, 1 g/L yeast extract, 15 g/L bacterial agar, in 6 ppt artificial seawater) to capture bacteria with different nutritional requirements. Colonies were grown for 5 days at 25 °C in aerobic conditions, and morphologically distinct colonies (n=120 in total) were picked and streak-purified twice on the same medium to ensure pure cultures. To remove bacterial biofilm to allow genotyping, colonies were picked, resuspended in 50 µL molecular biology grade $H_2O$, heated at 95ºC for 5 minutes, frozen at -70ºC for 5 minutes, then centrifuged for 10 minutes on a table-top mini-centrifuge (5,500 rpm / 2,000 xg). Colonies were PCR amplified using 16S universal primers 27F (27F: 5'- AGAGTTTGATCATGGCTCA -3') and 1492R (1492R: 5'- TACGGTTACCTTGTTACGACTT -3') (*78*) and Sanger sequenced for genotyping.

Isolated bacterial strains were grown in Marine Broth (37.4 g/L marine broth 2216 (Millipore) in $H_2O$) or Peptone-Yeast Agar (5 g/L peptone and 1 g/L yeast extract in artificial seawater with reduced salinity (6 ppt)) at 25 ºC in a shaking incubator (90 rpm) and maintained in co-culture with *C. neogracilis* for long-term culturing, since they did not survive glycerol stocks.

##### ***Synthetic community complementation experiments***

An early to mid-exponential phase growing culture of axenic *C. neogracilis* was inoculated with *Halopseudomonas litoralis, Rheinheimera baltica* or *Limnobacter thiooxidans* to a final concentration of 50 000 bacteria/ mL, to achieve a ~ 1:1 bacteria:diatom ratio. Cultures were allowed to acclimate for 7 days. Then, chlorophyll *a* fluorescence growth assays were performed as described above.

##### ***Optical density bacterial growth assays***

Liquid cultures of *H. litoralis, R. baltica,* or *L. thiooxidans* were diluted to a starting Optical density at 600 nm (OD600) of 0.05, inoculated with 0.5 µM, 1 µM or 2 µM of 4-aminophenol or the equivalent volume of DMSO, aliquoted in a 96-well plate, sealed with Breath-easy membrane, and grown over 72 hours in a shaking incubator (90 rpm) at 25 °C. OD600 was measured at T0.5, T4, T24, T48 and T72 using a Spark Multimode Microplate Reader (TECAN).

##### ***Bacterial biotransformation experiment and sample collection***

Liquid cultures of *H. litoralis, R. baltica,* or *L. thiooxidans* were grown over three days to stationary phase and diluted 1:10 with diluted marine broth (for *H. litoralis* and *R. baltica,* 1:5 v/v marine broth in sterile water) or diluted peptone-yeast broth (for *L. thiooxidans,* 1:5 v/v peptone-yeast broth in sterile water). Diluted cultures were inoculated with 4-aminophenol at 1 µM or the equivalent volume of DMSO, aliquoted in a 96-well plate, sealed with Breath-easy membrane, and grown over 24 hours in a shaking incubator (90 rpm) at 25 °C. At T0.5, T04 and T24, 10 µL of culture from each well was pipetted into a V-bottom plate, sealed, and frozen at -70 °C until further processing.

Additionally, to test for bioaccumulation, at T24 60 µL of bacterial culture was pipetted into a 96-well V-bottom plate and centrifuged at maximum speed for 10 minutes at room temperature. 10 µL of the derived supernatant were pipetted into a new 96-well plate, which was sealed and frozen at -70 °C until further processing.

##### ***Metabolomics sample extraction***

Samples were extracted using the cold organic solvent extraction protocol as previously described (*79*). In brief, samples were thawed at 4 °C and 10 µL of each sample was combined with 40 µL acetonitrile:methanol (1:1, v/v) containing an isotope-labelled internal standard mixture (final concentration 500 nM) consisting of phenylalanine-d5, tryptophan-d5, ibuprofen-d4, tolfenamic acid-d4, estriol-d3, diclofenac-d4, warfarin-d5, chloramphenicol-d5, nafcillin-d5, and caffeine-d9. Samples were incubated at -20°C for ≥1 h, and centrifuged (3000 × g, 15 min, 4°C). 20 µL of supernatant from each well was transferred into new 96-well plates and stored at -70°C until analysis.

##### ***Targeted LC-MS/MS analysis and quantification of 4-aminophenol***

Samples were analysed using an Agilent 1290 Infinity II HPLC system coupled to an Agilent 6495 Triple Quadrupole mass spectrometer operating in positive electrospray ionization mode. Chromatographic separation was performed on a InfinityLab Poroshell 120 HILIC-Z column (2.1 × 50 mm, 2.7 µm; Agilent). Mobile phase A consisted of water containing 0.1% formic acid, and mobile phase B consisted of acetonitrile containing 0.1% formic acid. The gradient was 0% A (0–1.0 min), increased linearly to 30% A (1.0–3.5 min), held at 30% A (3.5–4.0 min), and returned to 0% A (4.0–4.1 min). Source parameters were as follows: drying gas 15 L/min, sheath gas 12 L/min, nebulizer 25 psi, capillary voltage +3500 V, nozzle 0 V, gas temperature 215°C, sheath gas temperature 300°C. The injection volume was 3 µL. Acquisitions include optimized metabolite-specific collision energies between 8–50 eV. Product ions and collision energies were optimized using compound-specific optimization, followed by the selection of three MRM transitions for 4-aminophenol quantification (m/z 110.1 → 65.0, 110.1 → 93.0, and 110.1 → 109.0), with collision energies of 25, 13, and 20 eV, respectively.

Calibration was based on a 11-point dilution curve using authentic standards 100 µM–10 pM, $R^2 = 0.970$ (fig. S4A, B), processed identically to samples. Peak integration was performed in MassHunter Quantitative Analysis for QQQ (Agilent, v12.1) using three MRM transitions per metabolite (MRM transitions, retention times, collision energies, polarity, and for all monitored transitions are provided in Table S1). 4-aminophenol peak areas were normalised to the spike-in internal standard phenylalanine-d5. Peaks were accepted within a ±0.5 min retention-time window. The limit of detection (LOD) and limit of quantification (LOQ) were calculated based on the signal to noise ratio (S/N=3 for LOD, S/N=10 for LOQ). Final concentrations were calculated using a Python-based workflow incorporating calibration fits (Fig. 4A). Raw metabolomic data will be deposited on MetaboLights before publication.

##### ***Untargeted LC-QTOF-MS data acquisition and processing***

Samples were analysed using an Agilent 1200 Infinity UHPLC system coupled to an Agilent 6550 quadrupole time-of-flight (QTOF) mass spectrometer. Chromatographic separation was performed on an InfinityLab Poroshell 120 HILIC column (2.1 × 100 mm, 1.9 µm; Agilent Technologies) maintained at 30 °C. Mobile phase A consisted of water containing 0.1%

formic acid, and mobile phase B consisted of acetonitrile containing 0.1% formic acid. The following gradient was applied at a flow rate of 0.6 mL $min^{-1}$: 0–1.0 min, 0% A; 3.5–4.0 min, linear increase to 30% A; and 4.1 min, 0% A, followed by a 0.3-min post-run period. The injection volume was 3 µL. Full-scan MS1 data were acquired separately in positive and negative electrospray-ionization modes over a mass range of *m/z* 50-1500 at an acquisition rate of 1 spectrum $s^{-1}$ (1,000 ms $spectrum^{-1}$; 8,128 transients per spectrum). Reference masses of *m/z* 121.0508 and 922.0097 were used in positive mode, while *m/z* 119.0363 and 1033.9881 were used in negative mode. The source parameters were as follows: gas temperature, 225 °C; drying-gas flow, 11 L $min^{-1}$; nebulizer pressure, 40 psi; sheath-gas temperature, 225 °C; sheath-gas flow, 10 L $min^{-1}$; capillary voltage, 3,000 V; nozzle voltage, 0 V; fragmentor voltage, 166 V; and octopole 1 RF peak-to-peak voltage, 450 V. Raw Agilent .d files were converted to centroided .mzML format using MSConvert in ProteoWizard (version 3.0.24212-8361512) with vendor peak picking (*80*). MS1 features were extracted in MZmine 4.9.0 using chromatogram building (a minimum of five consecutive scans; *m/z* tolerance: 0.005 Da or 10 ppm), LOESS smoothing over five scans and local-minimum resolving (peak duration: 0.05-0.50 min). Features were aligned using an *m/z* tolerance of 0.001 Da or 5 ppm and a retention-time tolerance of 0.10 min and were subsequently gap-filled using the same tolerances and a minimum of two scans (*81*).

All downstream data analyses was conducted in Python (version 3.10.9). Feature tables (m/z, retention time and peak intensity per sample) from positive and negative ionisation mode were analysed separately using whole-culture extracts only. Intensities of zero were treated as not detected. Intensities were normalised by probabilistic quotient normalisation (PQN), using as reference the median profile of features detected in ≥ 50% of samples.

To conduct differential abundance and create volcano plots, 4-aminophenol-treated samples (1 µM) were compared with DMSO-treated samples at each timepoint, for each strain and the abiotic control. Features detected in fewer than 50% of samples in both groups were excluded. Remaining missing values were replaced with half of the feature's minimum observed intensity, and data were log2-transformed. Differences were tested with Welch's t-test, and p-values were corrected for multiple testing by the Benjamini–Hochberg procedure, pooling positive and negative mode features within each comparison. Features with FDR $< 0.05$ and $|\text{log2 fold change}| \geq 1$ were considered significantly changed. A significantly changed feature was classified as also changing in abiotic conditions if it changed in the same direction in the abiotic control (uncorrected $p < 0.05$); all other significant features were considered to change only in the presence of bacteria.

Significantly changed features were putatively annotated (MSI level 3 (*82*)) by accurate mass against a custom library. The library contained 26 known or predicted 4-aminophenol transformation products, including degradation pathway intermediates, conjugates and oxidation products, and 113 common bacterial metabolites (amino acids, central carbon metabolites, nucleotides, cofactors, osmolytes, dipeptides and quorum-sensing molecules). Theoretical m/z values were calculated from monoisotopic masses, and a match required a mass error $\leq 10$ ppm. $[M+H]^+$ and $[M-H]^-$ ions were accepted on their own. Adduct ions ($[M+NH_4]^+$, $[M+Na]^+$, $[M+Cl]^-$, $[M+HCOO]^-$) were accepted only if the corresponding protonated or deprotonated ion was detected within ± 0.1 min. Detection of the same compound in the opposite ionisation mode (± 0.2 min) was recorded as additional support. To avoid counting a compound more than once, $^{13}C$ isotopes ($\Delta m = 1.0034$ Da), M+2 isotopes ($^{37}Cl$, $^{34}S$, $^{41}K$), adducts and split peaks ($\leq 10$ ppm, same retention time) of other significant features were flagged as redundant.

To conduct principal component analysis (PCA) and multivariate statistics, features from both ionisation modes detected in $\geq 50\%$ of samples were combined for each timepoint, missing values were replaced as above, and data were log2-transformed, mean-centred and Pareto-scaled before PCA. Effects of strain, 4-aminophenol treatment and their interaction on the bacterial metabolome were tested by two-way PERMANOVA on Euclidean distances

(999 permutations, sequential sums of squares), using bacterial cultures only. Homogeneity of group dispersions was assessed with a permutation test on distances to group centroids (PERMDISP-type). Additionally, each feature was tested by two-way ANOVA with the same terms, with Benjamini–Hochberg correction per term (FDR < 0.05). Abiotic controls were included in the PCA for comparison but excluded from the statistical tests. Full statistical results (PERMANOVA, dispersion tests and per-feature ANOVA) are provided in **Data S3**. Raw metabolomic data will be deposited on MetaboLights before publication.

##### ***Bacterial whole genome sequencing sample preparation***

Pure cultures of *Halopseudomonas litoralis, Limnobacter thiooxidans* and *Rheinheimera baltica* were grown in marine broth or peptone-yeast broth until cloudy, 3 to 5 days at 25 °C. Cells were pelleted by centrifugation (4000 g,10 minutes) and supernatant was removed. The pellets were resuspended in 1 mL PBS to wash, added to an Eppendorf tube, pelleted again, and supernatant was removed again. Pellets between 15 and 50 mg were resuspended in 500 µL Zymo 1X DNA/RNA Shield™ and shipped to Plasmidsaurus GmBH for sequencing.

##### ***Bacterial whole genome library preparation, sequencing, and data analysis pipeline***

DNA was extracted from each pellet and amplification-free long-read sequencing libraries were constructed using v14 library prep chemistry, including minimal fragmentation of the input genomic DNA in a sequence-independent manner via tagmentation. Libraries were sequenced using Oxford Nanopore with a primer free protocol using R10.4.1 flow cells.

Oxford Nanopore Technologies (ONT) sequencing data were basecalled using Dorado v4.3 (https://github.com/nanoporetech/dorado) in super-accurate mode with the default Q10 quality filtering. Reads shorter than 300 bp were removed, and the highest-quality 95% of reads were retained using Filtlong v0.2.1 (https://github.com/rrwick/Filtlong)**.** Genome size was estimated using Lrge v0.2.1 (*83*)**,** and multiple read subsets with optimized sequencing coverage were generated using Autocycler (*84*)**.**

*De novo* genome assembly was performed using Autocycler, which generated multiple assemblies from the subsampled read sets using three independent assemblers: Flye v2.9.6+(*85*)**,** with parameters optimized for high-quality ONT reads; Hifiasm (*86*, *87*)**;** and Plassembler v1.8.0+ (*88*) for plasmid detection and assembly. Following assembly, low-depth and small contigs were removed. Assemblies were subsequently compressed, clustered, trimmed, resolved, and cleaned using Autocycler to generate a consensus assembly. The final assembly was rotated to an optimal starting position using dnaapler (*89*).

Genome annotation was performed using Bakta v1.11 (*90*). Assembly graphs were visualized with Bandage v0.8.1 (*91*), and genome completeness and contamination were assessed using CheckM v1.2.2 (*92*). Species identification and plasmid classification were performed with Sourmash v4.9.4 (*93*) against a custom database comprising GTDB release rs226 (*94*), RefSeq plasmid sequences (*95*), and phage reference sequences.

For structural variant analysis, the *de novo* assembly was aligned to the reference genome using minimap2 v2.30 (*96*), and insertions and deletions larger than 50 bp were identified from the assembly-to-assembly alignment using paftools.js (*96*). Small variants, including single nucleotide polymorphisms (SNPs) and short insertions/deletions, were identified by first preprocessing ONT reads with Filtlong v0.2.1 to obtain up to 100× coverage. Filtered reads were aligned to the reference genome using minimap2 v2.30, and variants were called with Clair3 v1.2.0 (*97*) using the bacterial-optimized model. Low-confidence and low-depth variants were excluded based on quality metrics. Variant confidence was reported as the Phred-scaled QUAL score, defined as (\mathrm{QUAL} = -10 \log_{10}(P)), where (P) is the probability that the variant call is incorrect. Variants were annotated and their predicted functional effects determined using SnpEff v5.4.0 (*98*) when an annotated reference genome was available. Fastq files of the three genomes are available at the European Nucleotide Archive under project accession PRJEB129351.

##### ***Functional annotation of 4-aminophenol degradation enzymes***

4-aminophenol degradation enzymes were recently described, in particular in *Burkholderia* sp. Strain AK-5 (*58*, *99*), *Pseudomonas taiwanensis* (*51*), and microbial communities from wastewater treatment plants (*47*). Based on these studies and on a search of the described enzymes in the KEGG database (*100*) (map00627, map00361), we collected a set of KEGG Orthologs (KOs) associated with the proposed degradation routes. Several routes are currently described for the conversion of 4-aminophenol (*47*); since no orthologs of monooxygenase SadBC, HQ dioxygenase PnpCD, and Dehydrogenase HapE were recovered in any of the three genomes, we restricted our analysis to pathway 1 (GuaD, PcFPMO2), pathway 2 (ApdB, ApdD1D2E), and pathway 3 (PnpG/NpcC, PnpF) for which supporting evidence was found (Fig. 4B, C). To identify candidate species with 4-aminophenol degradation capacity, we conducted functional annotation of each isolated strain using KOfamScan (*101*), a gene functional annotation tool based on KEGG Orthology and Hidden Markov models. We implemented KOfamScan within a Snakemake workflow using the protein fasta files (*.faa) from every isolated genome as input. As parameters, the tool requires the ‘profiles’ and ‘ko_list’ previously downloaded from the KOfam database (*101*). The packages required to run the tool were downloaded using conda with the following specifications: ruby==4.0.2; hmmer==3.4 and parallel==20260422. For every input file, KOfamScan generated an output file (*.txt) with a list of gene names, assigned KOs, the KO-specific score threshold, the score, the E-value and the KO definition. We used these files to look for the presence or absence of the KOs involved in the degradation of 4-aminophenol. We first parsed and retrieved the list of KOs in every file using a Python script, and then searched for the specific set of KOs within all the KOs list. A KO was considered present when its score was above the default threshold used by KofamScan (high confidence orthologs, ‘yes*’ in **Data S2**), or when the KO was recovered more than once with a statistically significant E-value (<0.01) despite a score below the threshold (lower-confidence orthologs, ‘yes’ in **Data S2**). KOs meeting neither criterion were recorded as absent (‘no’ in **Data S2**). Four proteins of the pathway-2 gene cluster (ApdD1, ApdD2, ApdE and ApdF) have no assigned KO in KEGG and therefore no KofamScan score; these were identified from genomic context rather than from the KO search and are labelled ‘present in the apdBCD1D2EF gene cluster’ in **Data S2**. For each retained candidate we report the EC number, locus tag and the protein sequence retrieved from the genome annotation, for all sequences scoring above or close to the threshold.

Candidates assigned with lower confidence (‘yes’), together with the sequences retrieved from genomic context, were further evaluated by a homology-based approach using BLASTP (https://blast.ncbi.nlm.nih.gov/Blast.cgi?PAGE=Proteins) (*102*) against proteins from organisms in which the corresponding activities have been characterised. Because several reference enzymes are poorly represented among bacteria – notably PcFPMO2 (K10215), characterised in the fungus *Phanerochaete chrysoporium* – searches were restricted to taxa known to carry the relevant functions (*Pseudomonas, Burkholderia, Rhodococcus* and *Acinetobacter* spp.), using the non-redundant protein database (NCBI) with default BLASTP parameters. Alignments were considered suggestive of homology at >30% amino acid identity over >50% of the query length with $E < 0.001$, and confident at >40-50% identity with query coverage >70%; candidates falling below these values were discarded. Where a reference enzyme has no close bacterial homolog, percent identities are reported against the closest characterised bacterial enzyme of the same family rather than against the original reference, and thus indicate family membership rather than the specific reaction. Percent identity, query coverage and E-value for every retained sequence are reported in **Data S2.** For the four unassigned cluster proteins, coding sequences flanking the apdB and apdC hits in the annotation were extracted and assigned by BLASTP as described above, and gene order and orientation were compared with the characterised apd cluster of acetaminophen-degrading *Pseudomonas* strains (*51*).

We note that the absence of a KO above threshold does not exclude the corresponding enzymatic activity, as functionally equivalent enzymes may be too divergent to be recovered by profile-based annotation. Accordingly, assignments resting on identities between 26% and 33% are considered tentative.

##### *Spatial distribution and co-ocurrence analysis of* C. neogracilis, H. litoralis, L. thiooxidans*, acetaminophen, and 4-aminophenol degrading genes*

*C. neogracilis* distribution was obtained by searching for the 18S sequence of *C. neogracilis* in the *Tara* Oceans Ocean Barcode Atlas (*59*), and searching *C. neogracilis* in the Ocean Biodiversity Information System (OBIS) (*103*). Distributions of *H. litoralis, R. baltica* and *L. thiooxidans* were obtained by searching the mOTU of each bacterial genome (*H. litoralis* = mOTUv4.0_011756; *R. baltica* = mOTUv4.0_083111; *L. thiooxidans* = mOTUv4.0_031507) in the Ocean Microbiomics Database (*60*, *104*) and comprised all metagenomic samples in which each species was detected. Distribution of acetaminophen in surface waters was compiled from several the UBA “Pharmaceuticals in the Environment” database, NORMAN EMPODAT, the IVL Swedish Environmental Research Institute, the U.S. National Water Quality Monitoring Council, and additional studies (*105–116*), see **Data S4**.

Overlay maps were plotted in Python (version 3.10.9) with Cartopy. To plot co-occurrence by sea region, each location was assigned to named sea regions using Natural Earth marine polygons (10m), with sub-basins merged into their parent sea (e.g. Gulf of Bothnia and Gulf of Finland into the Baltic Sea). Locations outside any polygon, such as estuary sites, were assigned to the nearest sea region within 150 km, and locations further away were excluded. For each region, we counted the locations of each organism and the acetaminophen detection sites. Regions in which *C. neogracilis* and acetaminophen were both recorded were plotted.

For every location of *H. litoralis, L. thiooxidans,* and all OMD sampling locations (the reference dataset), we calculated the great-circle (haversine) distance to the nearest *C.*

*neogracilis* record. Each location was classified as having a *C. neogracilis* record within 50 km or not, and the proportion of locations with a nearby *C. neogracilis* record was plotted. Co-occurrence of 4-aminophenol degrading genes was obtained by searching for the sequences of the genes within the apdBCD1D2EF gene cluster from *H. litoralis* (K20419, K22314, NDGIJA_00415, NDGIJA_00416, NDGIJA_00417, NDGIJA_00418, K04098, and K00217) in the Tara Oceans Ocean Gene Atlas (*61*, *117*). Co-occurrence of genes was plotted on the world map from above with coloured dots showing the number of genes found in each location.

### Supplementary Figures

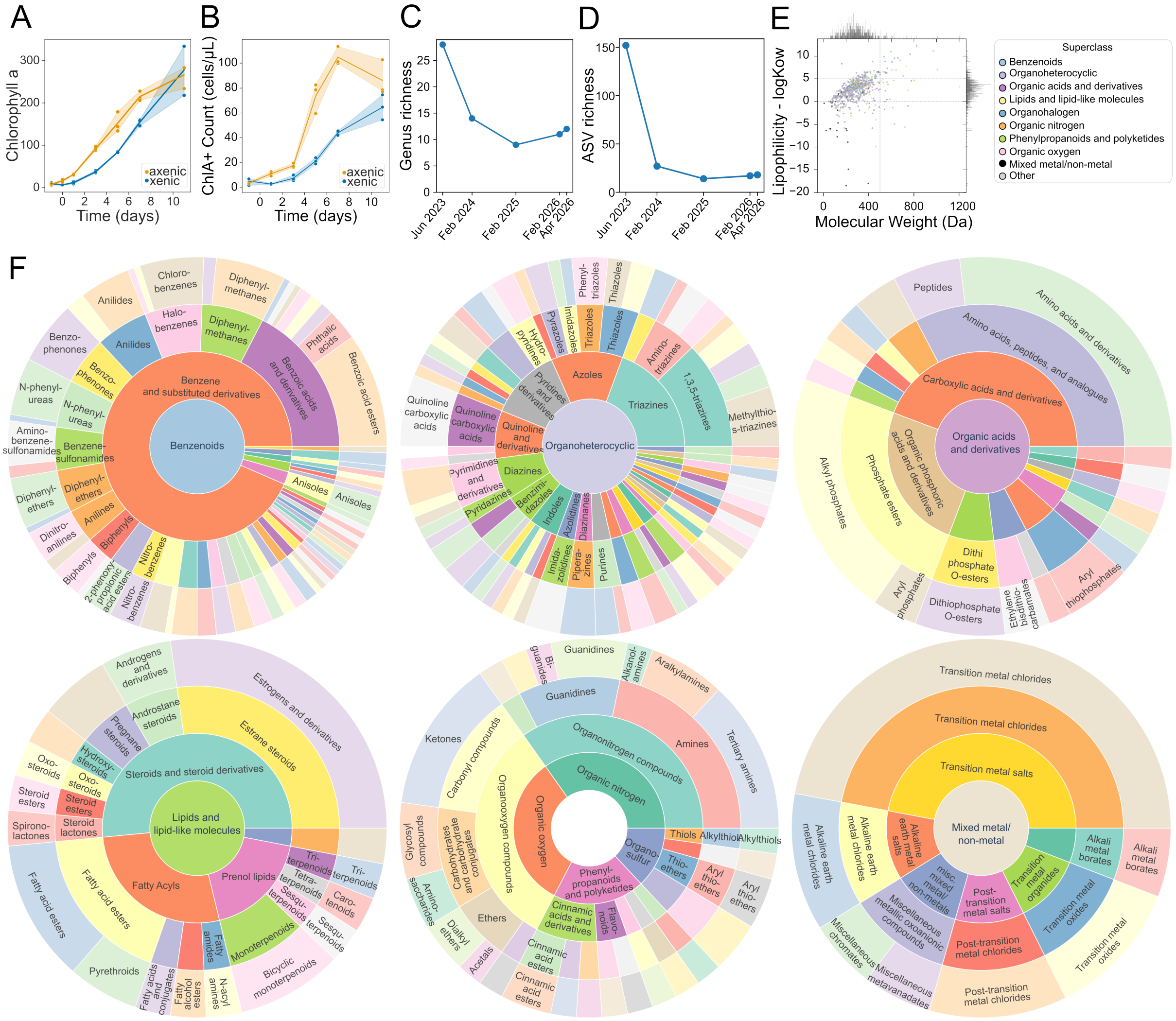



**Supplementary Figure 1. A.** Chlorophyll *a* fluorescence and **B.** flow cytometry counts of Chlorophyll *a*-positive cells of xenic (blue) and axenic (orange) *C. neogracilis* over time. Cultures were time-matched, i. e. fluorescence measurements and flow cytometry measurements were conducted on the same culture on the same day. **C.** *C. neogracilis* microbiome genus richness over time. **D.** *C. neogracilis* microbiome ASV richness over time. **E.** Molecular weight (Da) and Lipohilicity (logKow) of compounds in the chemical pollutant library. **F.** Sunburst plots of each Superclass in the chemical pollutant library, according to ClassyFire (*75*) (detailed classification in Data S1).

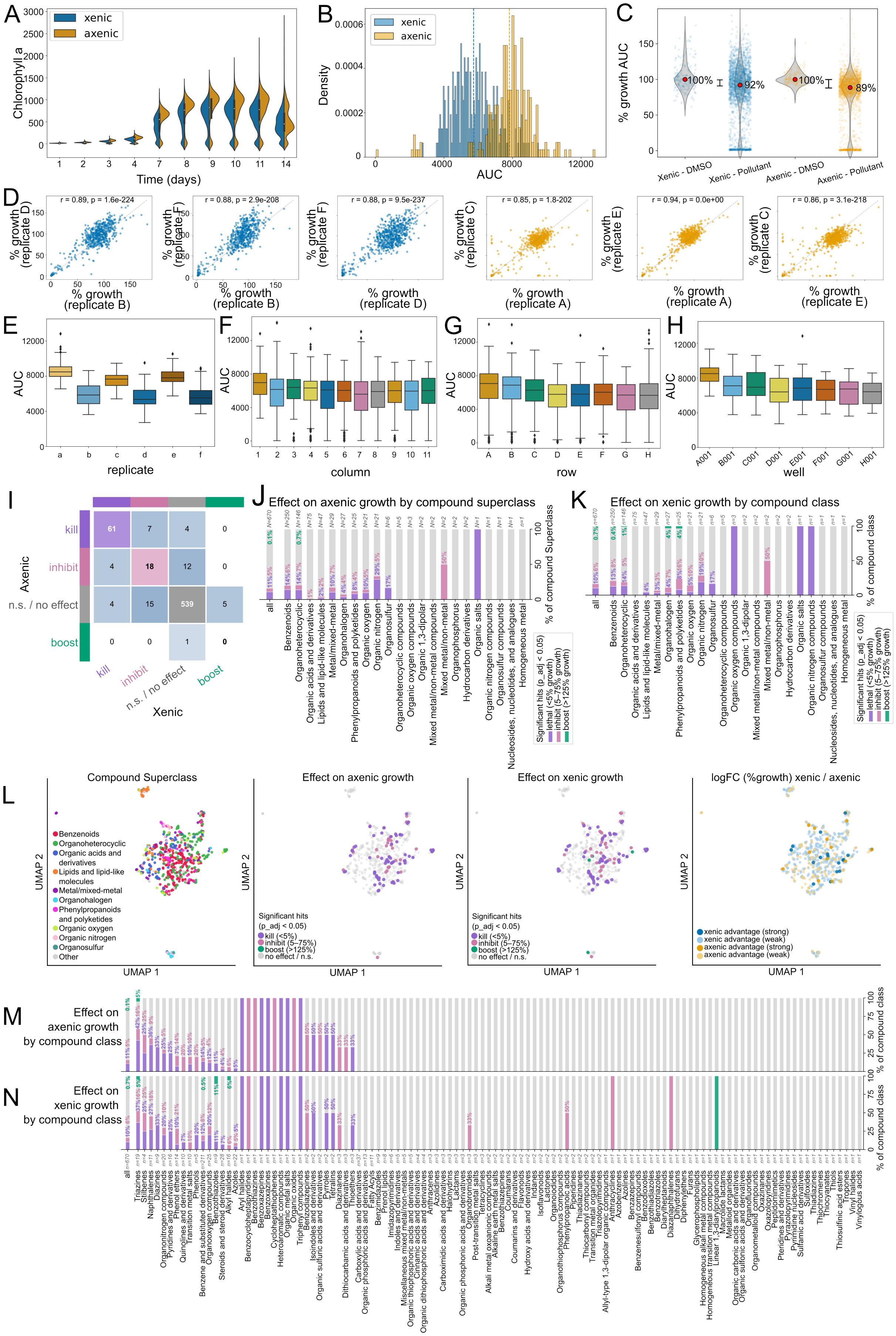

A
xenic
axenic
Chlorophyll a
0 500 1000 1500 2000 2500 3000
1 2 3 4 7 8 9 10 11 14
Time (days)
B
xenic
axenic
Density
0 0.0002 0.0004 0.0006
0 4000 8000 12000
AUC
C
% growth AUC
0 50 100 150
100%
92%
100%
89%
Xenic - DMSO
Xenic - Pollutant
Axenic - DMSO
Axenic - Pollutant
D
r = 0.89, p = 1.6e-224
% growth (replicate D)
0 50 100 150
0 50 100 150
% growth (replicate B)
r = 0.88, p = 2.9e-208
% growth (replicate F)
0 50 100 150
0 50 100 150
% growth (replicate B)
r = 0.88, p = 9.5e-237
% growth (replicate F)
% growth (replicate D)
r = 0.85, p = 1.8-202
% growth (replicate C)
% growth (replicate A)
r = 0.94, p = 0.0e+00
% growth (replicate E)
% growth (replicate A)
r = 0.86, p = 3.1e-218
% growth (replicate C)
% growth (replicate E)
E
AUC
0 4000 8000 12000
a b c d e f
replicate
F
AUC
0 4000 8000 12000
1 2 3 4 5 6 7 8 9 10 11
column
G
AUC
0 4000 8000 12000
A B C D E F G H
row
H
AUC
0 4000 8000 12000
A001 B001 C001 D001 E001 F001 G001 H001
well
I
Axenic
kill 61 7 4 0
inhibit 4 18 12 0
n.s. / no effect 4 15 539 5
boost 0 0 1 0
kill inhibit n.s. / no effect boost
Xenic
J
Effect on axenic growth by compound superclass
all N=670 11% 5% 0.1%
Benzenoids N=250 14% 6%
Organoheterocyclic N=146 14% 7% 0.7%
Organic acids and derivatives N=75 1%
Lipids and lipid-like molecules N=47 2% 2%
Metal/mixed-metal N=29 10% 7%
Organohalogen N=27 4% 4%
Phenylpropanoids and polyketides N=25 8% 4%
Organic oxygen N=21 10% 5%
Organic nitrogen N=21 29% 5%
Organosulfur N=6 17%
Organoheterocyclic compounds N=5
Organic oxygen compounds N=3
Organic 1,3-dipolar N=2
Mixed metal/non-metal compounds N=2
Mixed metal/non-metal N=2 50%
Organophosphorus N=2
Hydrocarbon derivatives N=2
Organic salts N=1
Organic nitrogen compounds N=1
Organosulfur compounds N=1
Nucleosides, nucleotides, and analogues N=1
Homogeneous metal n=1
0 50 100
% of compound Superclass
Significant hits (p_adj < 0.05)
lethal (<5% growth)
inhibit (5–75% growth)
boost (>125% growth)
K
Effect on xenic growth by compound class
all n=670 10% 6% 0.7%
Benzenoids n=250 13% 8% 0.4%
Organoheterocyclic n=146 14% 5% 1%
Organic acids and derivatives n=75
Lipids and lipid-like molecules n=47 4%
Metal/mixed-metal n=29 3% 3%
Organohalogen n=27 4% 7% 4%
Phenylpropanoids and polyketides n=25 8% 16% 4%
Organic oxygen n=21 5% 10%
Organic nitrogen n=21 19% 10%
Organosulfur n=6 17%
Organoheterocyclic compounds n=5
Organic oxygen compounds n=3
Organic 1,3-dipolar n=2
Mixed metal/non-metal compounds n=2
Mixed metal/non-metal n=2 50%
Organophosphorus n=2
Hydrocarbon derivatives n=2
Organic salts n=1
Organic nitrogen compounds n=1
Organosulfur compounds n=1
Nucleosides, nucleotides, and analogues n=1
Homogeneous metal n=1
0 50 100
% of compound class
Significant hits (p_adj < 0.05)
lethal (<5% growth)
inhibit (5–75% growth)
boost (>125% growth)
L
Compound Superclass
Benzenoids
Organoheterocyclic
Organic acids and derivatives
Lipids and lipid-like molecules
Metal/mixed-metal
Organohalogen
Phenylpropanoids and polyketides
Organic oxygen
Organic nitrogen
Organosulfur
Other
UMAP 2
UMAP 1
Effect on axenic growth
Significant hits (p_adj < 0.05)
kill (<5%)
inhibit (5–75%)
boost (>125%)
no effect / n.s.
UMAP 2
UMAP 1
Effect on xenic growth
Significant hits (p_adj < 0.05)
kill (<5%)
inhibit (5–75%)
boost (>125%)
no effect / n.s.
UMAP 2
UMAP 1
logFC (%growth) xenic / axenic
xenic advantage (strong)
xenic advantage (weak)
axenic advantage (strong)
axenic advantage (weak)
UMAP 2
UMAP 1
M
Effect on axenic growth by compound class
11% 5% 0.1%
42% 16% 5%
25% 25%
36% 9%
33%
25% 5%
25%
7% 14%
20%
10% 10%
20%
14% 5%
12% 4%
11%
4% 4%
6%
5%
50%
50%
50%
50%
50%
33%
33%
33%
0 25 50 75 100
% of compound class
N
Effect on xenic growth by compound class
10% 6% 0.7%
37% 16% 5%
25% 25%
27% 18%
33%
20% 10%
25%
10% 21%
7%
10%
20%
12% 8% 0.5%
20% 12%
11% 11%
7%
6% 6%
5% 5%
50%
50%
50%
50%
33%
33%
33%
50%
0 25 50 75 100
% of compound class
all n=670
Triazines n=19
Stilbenes n=4
Naphthalenes n=11
Diazines n=9
Organonitrogen compounds n=20
Pyridines and derivatives n=16
Phenol ethers n=14
Quinolines and derivatives n=10
Transition metal salts n=10
Phenols n=5
Benzene and substituted derivatives n=211
Organooxygen compounds n=25
Benzothiazoles n=9
Steroids and steroid derivatives n=28
Alkyl halides n=16
Azoles n=22
Aryl halides n=1
Benzocycloheptapyridines n=1
Benzothiazines n=1
Benzoxazepines n=1
Benzoxazines n=1
Cycloheptathiophenes n=1
Heteroaromatic compounds n=1
Organic metal salts n=1
Organic oxides n=1
Triphenyl compounds n=1
Benzodiazepines n=2
Isoindoles and derivatives n=2
Organic sulfuric acids and derivatives n=2
Pyrroles n=2
Tetralins n=2
Diazinanes n=3
Dithiocarbamic acids and derivatives n=3
Thioethers n=3
Carboxylic acids and derivatives n=37
Organic phosphoric acids and derivatives n=13
Fatty Acyls n=11
Benzimidazoles n=9
Prenol lipids n=8
Imidazopyrimidines n=6
Indoles and derivatives n=5
Miscellaneous mixed metal/non-metals n=5
Organic thiophosphoric acids and derivatives n=5
Cinnamic acids and derivatives n=4
Organic dithiophosphoric acids and derivatives n=4
Anthracenes n=3
Azolidines n=3
Carboximidic acids and derivatives n=3
Halohydrins n=3
Lactams n=3
Organic phosphonic acids and derivatives n=3
Organobromides n=3
Post-transition metal salts n=3
Tetracyclines n=3
Alkali metal oxoanionic compounds n=2
Alkaline earth metal salts n=2
Benzothiazepines n=2
Coumarans n=2
Coumarins and derivatives n=2
Flavonoids n=2
Hydroxy acids and derivatives n=2
Indanes n=2
Isoflavonoids n=2
Lactones n=2
Organoiodides n=2
Organothiophosphorus compounds n=2
Phenylpropanoic acids n=2
Piperidines n=2
Thiadiazinanes n=2
Thiocarbonyl compounds n=2
Transition metal organides n=2
Triazolopyrimidines n=2
Allyl-type 1,3-dipolar organic compounds n=1
Anthracyclines n=1
Azobenzenes n=1
Azolines n=1
Benzazepines n=1
Benzenesulfonyl compounds n=1
Benzodioxoles n=1
Benzothiadiazoles n=1
Benzotriazoles n=1
Diarylheptanoids n=1
Diazanaphthalenes n=1
Dihydrofurans n=1
Diphenylethers n=1
Furans n=1
Glycerophospholipids n=1
Homogeneous alkali metal compounds n=1
Homogeneous transition metal compounds n=1
Linear 1,3-diarylpropanoids n=1
Macrolide lactams n=1
Metalloid organides n=1
Organic carbonic acids and derivatives n=1
Organic sulfonic acids and derivatives n=1
Organofluorides n=1
Organometalloid compounds n=1
Oxazinanes n=1
Oxazolopyridines n=1
Peptidomimetics n=1
Pteridines and derivatives n=1
Pyrazolopyrimidines n=1
Pyrimidine nucleosides n=1
Sulfamic acid derivatives n=1
Sulfoxides n=1
Thiadiazines n=1
Thiochromenes n=1
Thiocyanates n=1
Thiols n=1
Thiosulfinic acid esters n=1
Tropones n=1
Vinyl halides n=1
Vinylogous acids n=1

**Supplementary Figure 2. A.** Chlorophyll *a* over time for axenic (orange) and xenic (blue) diatom growth, showing distribution across 670 marine pollutants. **B.** Area under curve (AUC) of axenic and xenic growth curves, in DMSO (left) and 670 pollutants (right). **C.** Histogram of AUC for DMSO control for axenic and xenic diatoms. **D.** Correlation plots of % growth for three replicates, for axenic (orange) or xenic (blue) diatoms. **E.** AUC for DMSO control per replicate. **F.** AUC per column of the 96-well plate. **G.** AUC per row of the 96-well plate. **H.** AUC of DMSO control per row of the 96-well plate. **I.** Heatmap of number of compounds that are lethal (purple), inhibiting (pink), or boosting (green) to either axenic or xenic diatoms. **J, K.** % of compounds in each ClassyFire Superclass that are lethal (purple), inhibiting (pink), or boosting (green) axenic **(J)** or xenic **(K)** diatom growth. Total number of compounds in each usage class is indicated on the left of each bar (N). **L.** UMAP plots of Morgan Fingerprints coloured by chemical class, axenic growth category, xenic growth category, or xenic vs axenic growth. **M, N.** Percentage of compounds in each compound Class that are lethal (purple), inhibiting (pink), or boosting (green) axenic **(M)** or xenic **(N)** diatom growth.

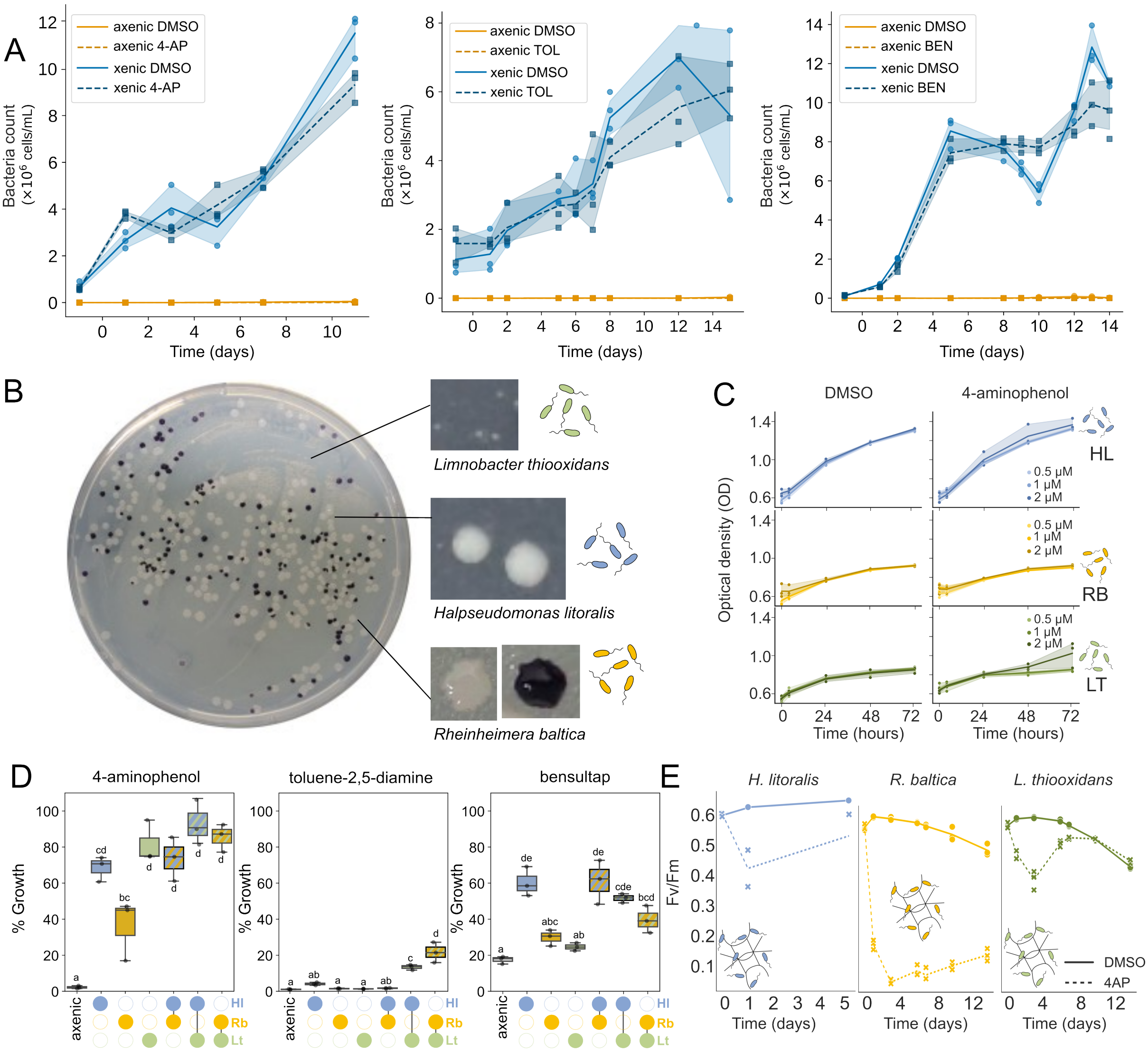


**Supplementary Figure 3. A.** Bacterial cell density over time in xenic and axenic *C. neogracilis* cultures treated with the three pollutants at 1 µM, or DMSO control. Bacterial counts were obtained through flow cytometry (n=3). **B.** Isolation of four strains from xenic *C. neogracilis* cultures on yeast-peptone agar. **C.** Optical density (OD) of *Halopseudomonas litoralis* (HL), *Rheinheimera baltica* (RB), or *Limnobacter thiooxidans* (LT), grown in the presence of 4-aminophenol or DMSO for 72 hours. **D.** % growth of *C. neogracilis* complemented with different combinations of bacterial strains, in the presence of the three pollutants at 1 µM. Letters above boxes indicate statistical groupings from a one-way ANOVA followed by Tukey's HSD post hoc test (family-wise $\alpha = 0.05$). Conditions that share a letter are not significantly different. n = 3 biological replicates per condition. **E.** Maximum quantum yield of Photosystem

II (Fv/Fm) of *C. neogracilis* complemented with *Halopseudomonas litoralis*, *Rheinheimera baltica*, or *Limnobacter thiooxidans*, exposed to 4-aminophenol (1 µM) or DMSO control (n=3).

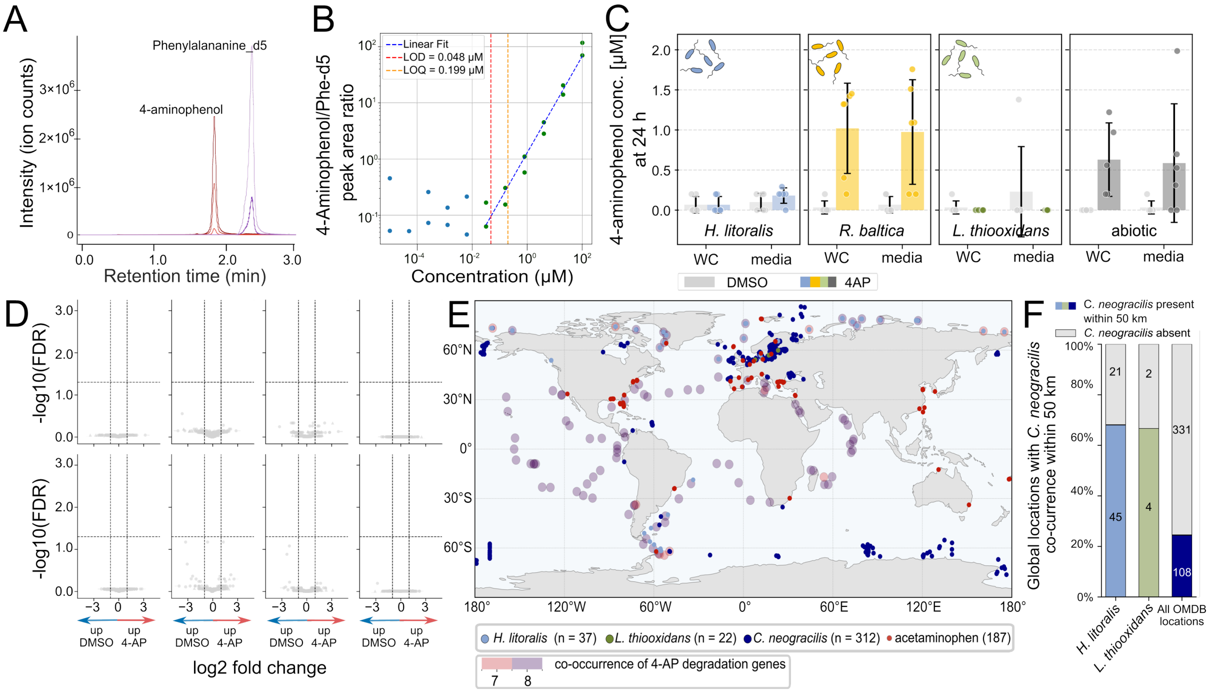


**Supplementary Figure 4. A.** Representative mass chromatogram of targeted LC-MS/MS to detect 4-aminophenol (red) and phenylalanine_d5 (isotopically labelled standard, purple). Each trace represents one precursor/product ion pair. **B.** Targeted LC-MS/MS calibration curve for 4-aminophenol using phenylalanine_d5 as an isotopically labelled internal standard. Blue line: linear fit of green data points; red line: limit of detection (LOD); yellow line: limit of quantification (LOQ). **C.** Bioaccumulation assay of 4-aminophenol in *H. litoralis*, *R. baltica*, *L. thiooxidans*, and abiotic control. Whole bacterial culture (WC) vs media. **D.** Volcano plots comparing metabolite features of bacterial cultures treated with 4-aminophenol (1 µM) or DMSO, at 4 and 24 hours after treatment. Features were acquired by LC-QTOF-MS (n = 6). **E.** Global distribution of *Chaetoceros neogracilis* diatoms (dark blue dots) derived from the Ocean Barcode Atlas (OBA) and the Ocean Biodiversity Information System (OBIS) (*118*, *119*) and global distribution of *H. litoralis* (light blue) and *L. thiooxidans* bacteria (green) derived from the Ocean Microbiomics Database (OMD) (*62*, *104*), overlaid with global detection of acetaminophen in surface waters (red dots) (*120*), and global co-occurrence of eight 4-aminophenol degradation genes from the apdBCD1D2EF gene cluster in *H. litoralis* across *Tara* Oceans sea surface samples (K20419, K22314, NDGIJA_00415, NDGIJA_00416, NDGIJA_00417, NDGIJA_00418, K04098, and K00217) derived from Ocean Gene Atlas (*61*, *117*). Scale bar shows the number of 4-aminophenol degradation genes present in each sampling site. **F.** Global co-occurrence of *C. neogracilis* with *H. litoralis* and *L. thiooxidans*. Each bar shows the share of sampling locations for each category with a *C. neogracilis* record within 50 km. Samples with the same coordinates were counted as one location.

**Table S1: Targeted mass spectrometry analysis of 4-aminophenol**

| compound | MRM transitions | Type | Retention time (RT) | Collision energy (CID) | Polarity | Fragmentor voltage (Frag) |
| --- | --- | --- | --- | --- | --- | --- |
| 4-aminophenol | 110.1 → 93.0 | Quantifier | 1.87 | 13.0 | +ESI | 166.0V |
| 4-aminphenol | 110.1 → 65.0 | Qualifier | 1.87 | 25.0 | +ESI | 166.0V |
| 4-aminphenol | 110.1 →109.0 | Qualifier | 1.87 | 20.0 | +ESI | 166.0V |
| phenylalanine-d5 | 171.1 → 125.1 | Quantifier | 2.39 | 13.0 | +ESI | 166.0V |
| phenylalanine-d5 | 171.1 → 80.0 | Qualifier | 2.39 | 45.0 | +ESI | 166.0V |
| phenylalanine-d5 | 171.1 → 106.0 | Qualifier | 2.39 | 33.0 | +ESI | 166.0V |
